# Donor-pair contrasts reveal missing individual signal in predicted T-cell responses

**DOI:** 10.64898/2026.12.04.771302

**Authors:** Zhen Zhang, Ning Chen, Sisi Deng, Chunqi Xu, Xi Wu, Meirong Qin, Ping Wang

## Abstract

Virtual-cell models aim to predict how an individual’s cells respond to a stimulus, yet their accuracy is usually scored against responses dominated by a program shared by all donors. We tested whether such models resolve how donors differ, using anti-CD3/CD28-stimulated naive CD4+ T cells from 89 donors in 17 culture batches. Contrasting donor pairs within each batch cancelled the shared program and separated donor differences in expression level from differences in stimulation response. A predictor that gave every donor an identical response still reached within-donor correlations of 0.69–0.88. Stack, CellOT and scGen predicted expression-level differences but not response differences: none reliably outperformed predicting no difference, and Stack’s 6.6-percentage-point gain over an input-matched baseline came almost entirely from smaller prediction magnitude. Response differences were weakly repeatable except in interferon-response genes. Claims of individualized prediction therefore require direct tests of between-donor response differences.

---

Human donors differ in how their immune cells respond to the same stimulus. Virtual-cell models promise to predict such responses from measurements that are easy to obtain, such as the transcriptome of resting cells, and predicting donor-specific responses to cytokines and activating stimuli in primary human cells is a stated aim of the field^1,2^. A stimulus, however, typically induces a large program shared by all donors together with smaller donor-specific deviations in magnitude, timing or regulation. An accurate prediction of each donor’s transcriptional change therefore does not by itself show that a model has learned how donors differ.

Subtracting matched unstimulated from stimulated expression does not remove this problem. The resulting response vector still contains the shared activation program, and whenever that program dominates gene-level variance, a model that predicts only the average response attains a high within-donor correlation while carrying no information about differences between donors. When a model improves on such a metric, it is therefore unclear whether it has learned how donors differ in their response, how they differ in expression level, or only the shared program.

Recent benchmarks have exposed related pitfalls^3–5^. Systema showed that systematic shifts inflate accuracy and proposed centering predictions on shared shifts^6^. Subsequent work calibrated metrics against uninformative baselines^7^, bounded recoverable resolution across replicates^8,9^, decomposed responses across contexts^10^ and documented how shared controls confound rankings^11,12^, and expression transformations reweight variance across gene abundances^13^. In primary human CD4+ T cells (Soskic et al.^14^), donor-transfer benchmarks of neural optimal transport (CellOT^15^) have evaluated stimulated-minus-control vectors using within-donor correlation, energy distance and program shifts^16^. Because each of these measures retains the shared stimulation direction, whether current models resolve donor differences in response has not been tested directly.

Here we test this question in primary human naive CD4+ T cells. We compared pairs of donors cultured in the same batch, which cancels the shared response, and separated donor differences in expression level from donor differences in response to stimulation. We then decomposed each model’s skill into directional agreement and magnitude, compared models after equivalent calibration, and measured how much of the donor-response signal replicated within the same culture. The comparison covered resting-RNA encoders^17,18^, in-context learning (Stack^19^), generative models^20,21^ and retrieval^22^, with individualized calibration^23^, cross-validated squared distance^24^ and forecast encompassing^25,26^. We find that the models tested learn which donors express genes more highly but not which donors respond more strongly, that the largest apparent gain reflects smaller prediction magnitude, and that interferon-response genes are the main exception.

## Results

### A donor-blind predictor still reaches high correlation

We first asked whether a high within-donor correlation requires a model to distinguish donors. We analysed primary naive CD4+ T cells from Soskic et al.^14^, in which cells from each donor were cultured in parallel with or without anti-CD3/CD28 stimulation for 16 h (Fig. 1a and Extended Data Table 5). For each of 89 donors in 17 culture batches, we drew four disjoint 256-cell subsets: an unstimulated input given to the models (*Q*_*i*_) and unstimulated (*C*_*i*_), stimulated (*S*_*i*_) and positive-control 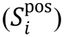 subsets used for evaluation. Single-reference models also received one anonymous reference donor (*d*_ref_), and all analyses used 7,087 genes. Each donor’s response, *R*_*i*_=*S*_*i*_−*C*_*i*_, can be written as a shared component plus a donor deviation, *µ*_*R*_+ δ_*i*_. Because donors in a batch were cultured together, the within-batch contrast *y*=*R*_*i*_−*R*_*j*_= δ_*i*_− δ_*j*_ cancels the shared component and retains only how two donors differ in their response (Fig. 1b; 183 donor pairs in 18 exchange groups). We scored each contrast *z* by skill relative to predicting no difference, *S*_*z*_=100(1−MSE_model_/MSE_zero_), so that *S*_*z*_>0 means a model outperforms the statement that two donors respond identically.

**Fig. 1.**
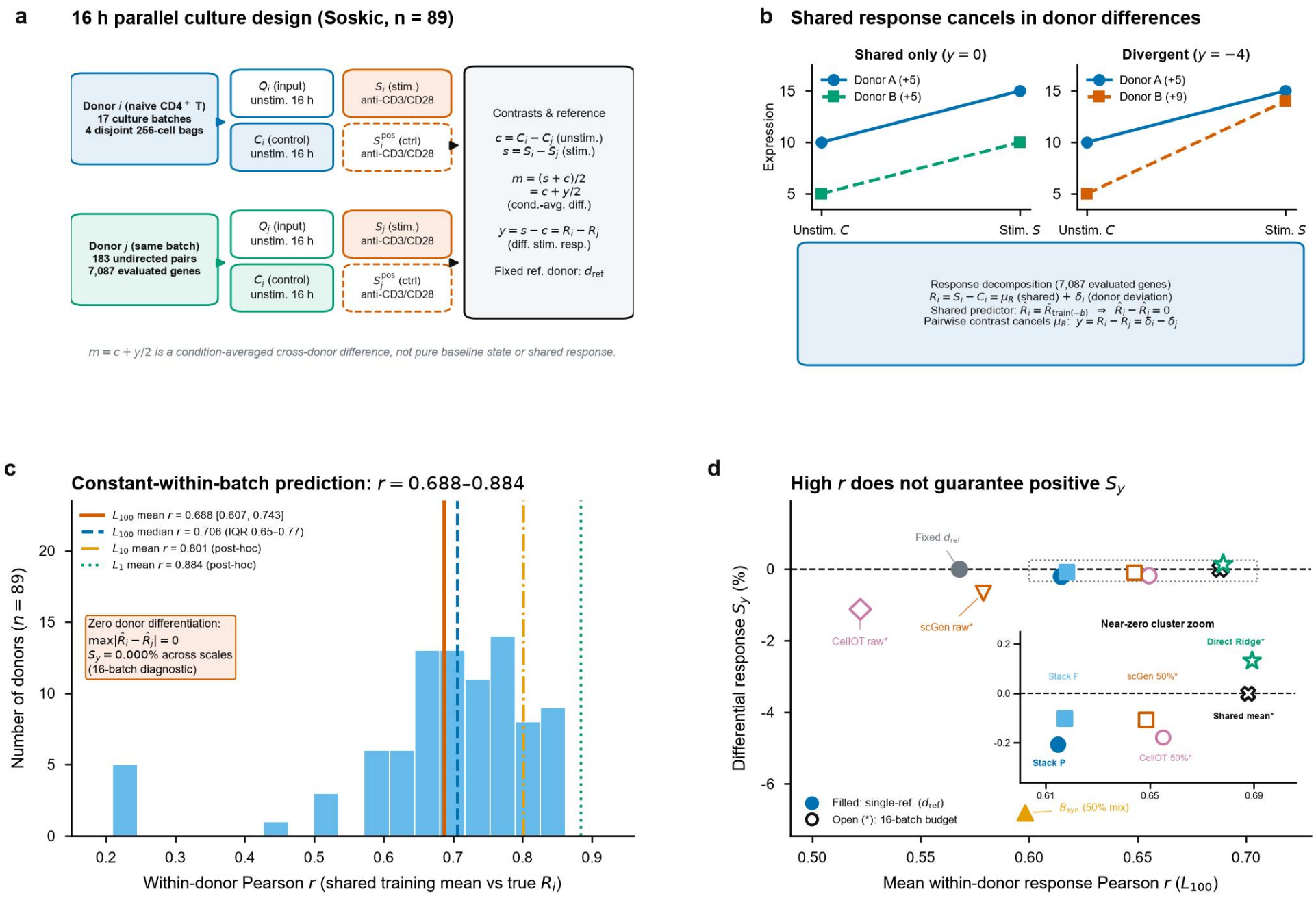
A donor-blind predictor reaches high within-donor correlation without resolving donor differences. a, Parallel 16 h culture design for primary human naive CD4+ T cells (Soskic, *n*=89 donors, 17 culture batches, 183 undirected pairs, 7,087 evaluated genes) with four disjoint 256-cell subsets 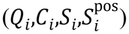 and anonymous fixed reference *d*_ref_, defining *c,s,m*=(*s*+*c*)/2=*c*+*y*/2, and *y*=*s*−*c*. b, Shared-only (*y*=0) versus divergent (*y*=−4) response illustration showing cancellation of *µ*_*R*_ in *y*=δ_*i*_−δ_*j*_. c, Within-donor Pearson *r* across 89 donors for the 17-fold LOBO shared training-mean predictor (*S*_*y*_=0.000% across all transforms): *L*_100_ histogram (mean *r*=0.688, 50,000-draw batch-bootstrap 95% CI 0.607 to 0.743; median 0.706) with *L*_10_ (0.801) and *L*_1_ (0.884) mean callouts. d, Mean within-donor response *r* versus *S*_*y*_ (%) under *L*_100_, separating single-reference predictors (*d*_ref_, filled) from 16-batch predictors (open with asterisks), with zoomed inset of the near-zero cluster.

We then built a predictor without any donor information by assigning every held-out donor the training-batch mean response in 17-fold leave-one-batch-out (LOBO) cross-validation. By construction, its differential-response skill was zero (*S*_*y*_=0%). Its mean within-donor Pearson correlation was nevertheless 0.69 (95% CI 0.61–0.74) under the primary scale *L*_100_(*x*)=log_2_(1+100*x*) and rose to 0.80 and 0.88 under the less compressive *L*_10_ and *L*_1_ scales (Fig. 1c and Extended Data Table 1). Across real predictors, within-donor correlation did not track differential-response skill (Fig. 1d). The input-matched arithmetic baseline (*B*_syn_) had a higher correlation than the fixed reference (0.60 versus 0.57) but a much lower *S*_*y*_ (−6.8% versus 0%), and 50%-mixed Stack and 16-batch CellOT and scGen reached correlations of 0.61–0.66 with negative *S*_*y*_. Only direct supervised ridge regression had a positive *S*_*y*_ (+0.13%). Within-donor correlation therefore mainly measures recovery of the shared activation program and cannot show whether a model predicts how donors differ.

### Stack predicts expression-level but not response differences

We next performed the prespecified primary comparison. Stack^19^, a single-cell foundation model that generates predictions from in-context examples, was prompted with a synthetic stimulated profile built from each donor’s unstimulated cells and the reference donor’s response (protocol P). The arithmetic baseline *B*_syn_ is the same synthetic profile without Stack, so the comparison isolates what the model adds; both predictions were mixed 50% with the reference profile before log transformation (Methods). Relative to *B*_syn_, Stack P reduced the error of predicted response differences by 6.60 percentage points (pp) of 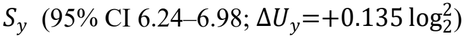, and a second inference seed gave the same estimate (Extended Data Table 3). Neither predictor, however, outperformed predicting no difference (*S*_*y*_ =−0.21% for Stack P and −6.81% for *B*_syn_).

To locate what Stack had learned, we evaluated four donor contrasts together (Fig. 2a): unstimulated (*c*=*C*_*i*_−*C*_*j*_), stimulated (*s*=*S*_*i*_−*S*_*j*_), condition-averaged (*m*=(*s*+c)/2), which captures differences in expression level, and differential response (*y*=*s*−*c*). Stack P improved *c* (+0.50%), *s* (+0.65%) and *m* (+1.24%; Bonferroni-adjusted 95% CI 0.42–2.43%; positive in 16 of 17 batches) but worsened *y* (−0.21%, −0.37 to −0.08%; positive in 2 of 17 batches). The exact identity *U*_*s*_+*U*_*c*_=2*U*_*m*_+*U*_*y*_/2 attributed the net gain on the two single-condition contrasts entirely to *m* (Fig. 2b), and the same pattern held within 14 of 17 batches (Fig. 2c), for a second seed and for Stack F, a protocol prompted with real reference cells (Fig. 2d). Stack therefore predicted which donors express a gene more highly in both conditions, but not which donors respond more strongly. Because *m* and *y* carried similar shares of variance (52% and 48%), a metric that pools the two conditions can report a gain driven by expression level alone.

**Fig. 2.**
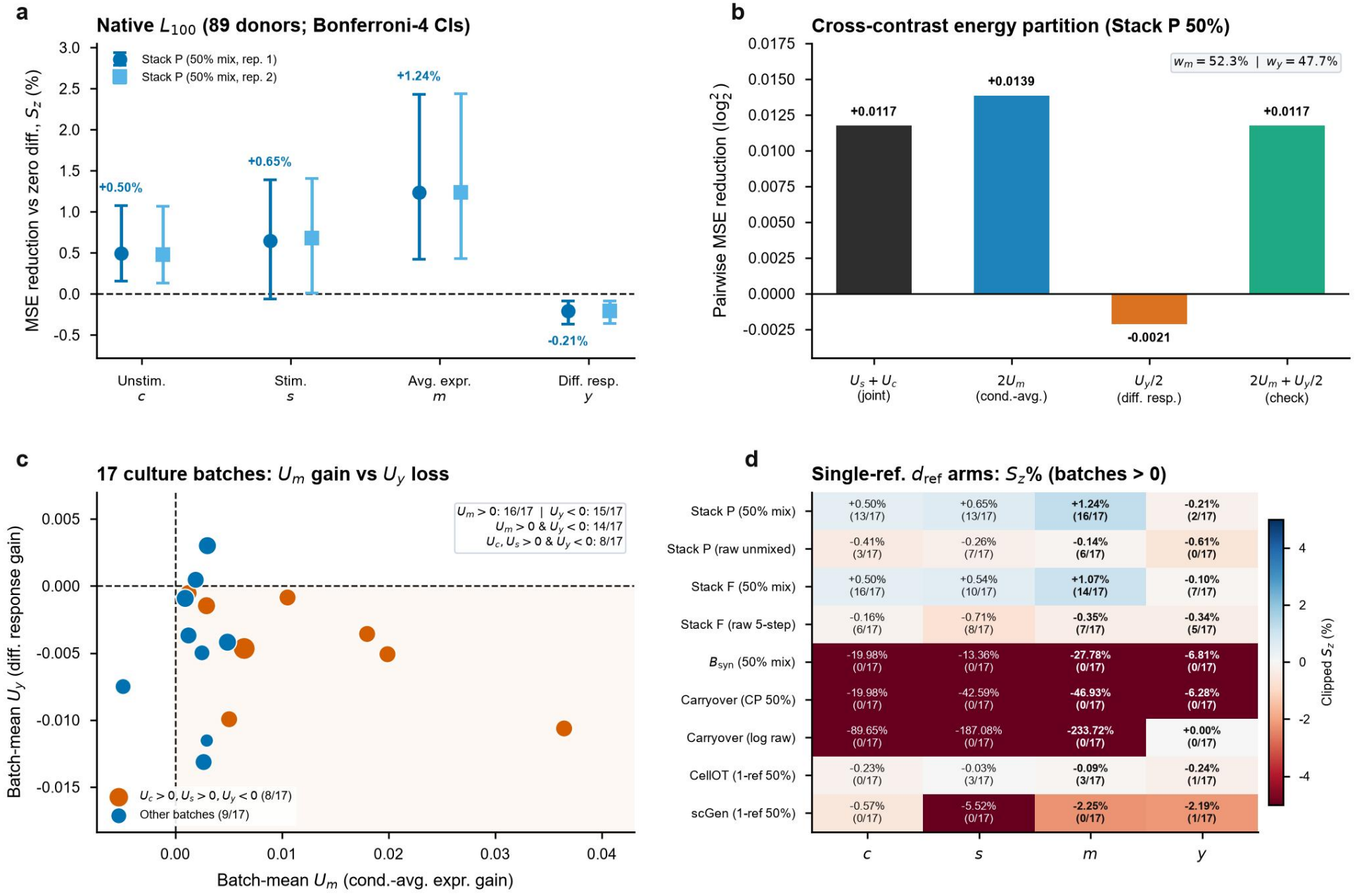
Stack improves donor contrasts in expression level but not in stimulation response. a, Uncalibrated *S*_*z*_ (%) relative to zero difference for Stack P (50% pre-log reference-mixed; seeds 1 and 2) across *c,s,m*, and *y* under native *L*_100_ (*n*=89, 17 batches, 7,087 genes; error bars, four-target Bonferroni-adjusted 95% batch-bootstrap CIs, 5,000 draws). b, Exact joint energy partition *U*_*s*_+*U*_*c*_=2*U*_*m*_+*U*_*y*_/2 for Stack P (50% mix, seed 1; *w*_*m*_=52.3%, *w*_*y*_=47.7%). c, Per-batch *U*_*m*_ versus *U*_*y*_ across 17 culture batches (area scaled by donor count): 14/17 batches show *U*_*m*_>0 with *U*_*y*_<0, and 8/17 show *U*_*c*_>0,*U*_*s*_>0,*U*_*y*_<0 (vermilion). d, Heatmap of uncalibrated *S*_*z*_ (%) and positive-batch counts (/17) distinguishing 50% reference-mixed from raw unmixed single-reference arms.

### Smaller magnitude, not direction, explains the gain

Why would a model that loses to the zero-difference prediction gain 6.6 pp over its baseline? Skill on any contrast depends on whether a prediction points in the right direction and whether it has the right size. We made this explicit with an exact post hoc decomposition (Fig. 3a and Extended Data Table 2). Writing *ρ*_*z*_ for the standardized inner product between predicted and observed contrasts (a dataset-level directional agreement, distinct from Pearson *r*) and *q*_*z*_ for the ratio of predicted to observed magnitude, 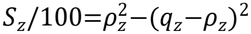. Positive skill therefore requires *ρ*_*z*_>0 and 0<*q*_*z*_<2 *ρ*_*z*_, and any change in skill splits into a directional term and a magnitude-mismatch term.

**Fig. 3.**
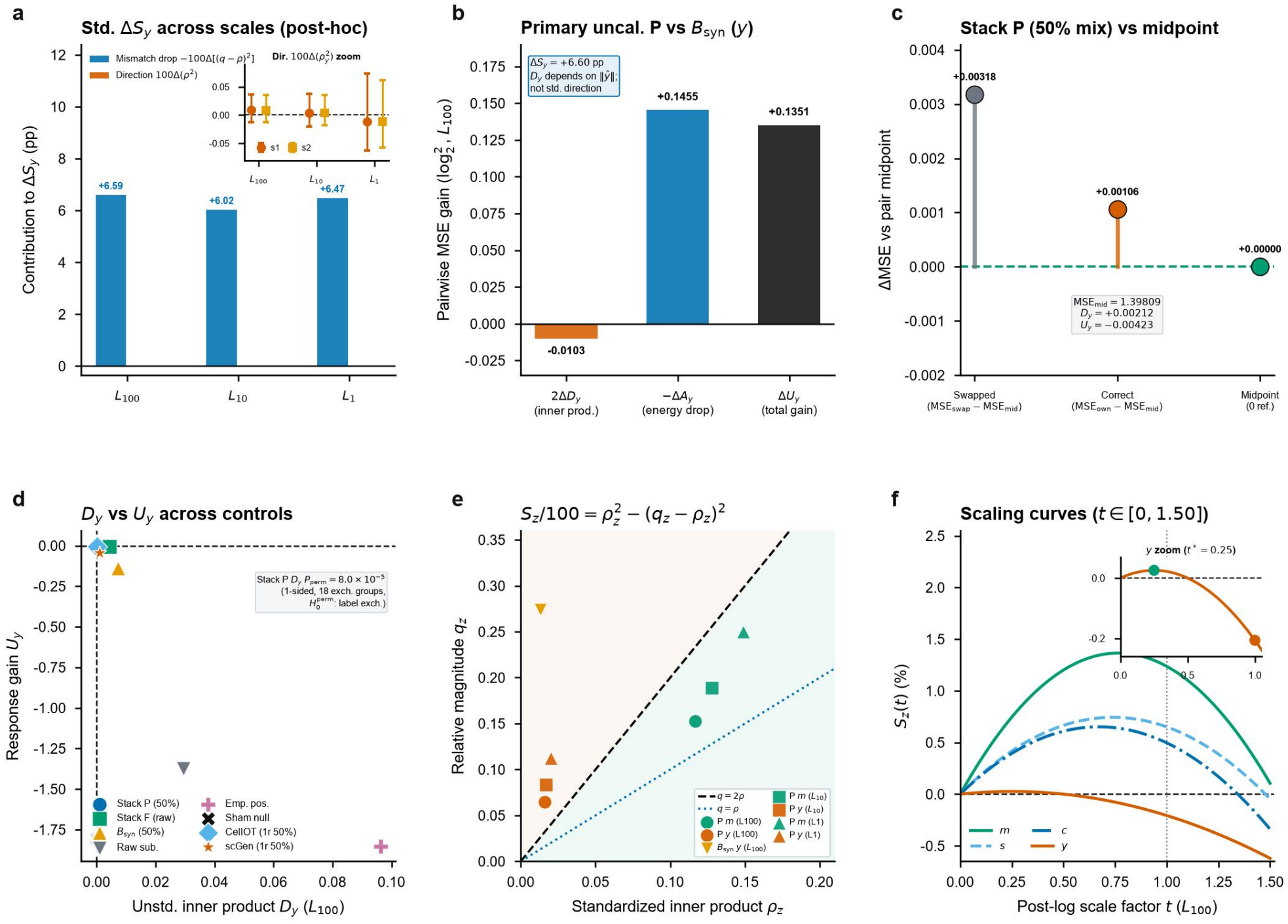
Smaller prediction magnitude, not better direction, explains the gain over the arithmetic baseline. a, Cross-scale standardized decomposition 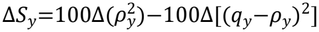 for Stack P versus *B*_syn_ (50% mix, native) under *L*_100_, *L*_10_, and *L*_1_, with inset zoom on squared standardized inner-product terms for both seeds (50,000-draw paired batch-bootstrap 95% CIs). b, Primary uncalibrated comparison (*L*_100_) showing unstandardized Δ*U*_*y*_=2Δ*D*_*y*_−Δ*A*_*y*_=−0.01031+0.14545=+0.13514 (*D*_*y*_ depends on ‖*ŷ*‖). c, Assignment MSE relative to pair midpoint (MSE_mid_=1.39809; Methods) for Stack P (50% mix). d, Unstandardized *D*_*y*_ versus *U*_*y*_ across models and controls (Raw sub., raw reference subtraction *S*_ref_−*Q*_*i*_; one-sided 18-exchange-group permutation *P*=8.0×10^−5^ against 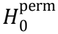). e, Completed-square (ρ_*z*_,*q*_*z*_) plane showing standardized inner product *ρ*_*z*_ versus relative magnitude *q*_*z*_ for Stack P (*m* and *y*) across *L*_100_,L_10_, and *L*_1_ plus *B*_syn_ (*y,L*_100_). f, Post-log scaling curves *S*_*z*_(*t*) over *t*∈[0,1.50] (*L*_100_; inset *y* zoom, *t*^*^=0.250, *t*_crit_=0.501).

Of the 6.60 pp gain over *B*_syn_ at *L*_100_, 6.59 pp (95% CI 6.23–6.97) came from reduced magnitude mismatch and 0.009 pp (−0.013 to 0.036) from directional agreement. The split was the same at *L*_10_ and *L*_1_ and for both seeds, and every directional interval included zero. *B*_syn_ predicted donor differences that were far too large, and Stack predicted smaller differences without pointing more accurately. In line with this, the unstandardized alignment term fell slightly (2Δ*D*_*y*_=−0.010) while the entire improvement came from lower prediction energy (−Δ*A*_*y*_=+0.145; Fig. 3b). Stack P did carry a weak donor-specific signal: matched donor pairs had lower error than label-swapped pairs (one-sided within-group permutation *P*=8.0×10^−5^), whereas a sham control showed no such signal (*P*=0.53; Fig. 3d). This signal was smaller than the cost of its magnitude, because predicting the midpoint of each donor pair outperformed Stack P’s own assignment (Fig. 3c). In the (*ρ*_*z*_,*q*_*z*_) plane, *m* met the positive-skill condition at every scale whereas *y* did not (Fig. 3e). Uniformly shrinking the predicted contrasts maximized *y* skill at one quarter of the original size (*t*^*^=0.25), and *y* skill turned negative beyond half the original size (*t*_crit_=0.50), whereas *c, s* and *m* remained positive up to 1.34–1.53 times the original size (Fig. 3f). The raw gain over the baseline thus reflects a correction of scale, which calls for comparing models after matched calibration.

### Matched calibration removes the response-difference gain

We therefore gave Stack P and *B*_syn_ the same magnitude correction, a scalar slope per contrast fitted in 17-fold LOBO cross-validation and clipped to [0, 1] (Extended Data Fig. 5b). After calibration under *L*_100_, Stack P kept an advantage in expression level (*S*_*m*_=+1.35% versus +0.58%; Δ*G*_*m*_=+0.77 pp, 95% CI 0.31–1.38) but not in response differences (*S*_*y*_=+0.023% versus +0.016%; Δ*G*_*y*_=+0.008 pp, −0.018 to 0.033; Fig. 4a). The gap between these two gains, +0.77 pp (0.31–1.36), stayed between 0.56 and 0.86 pp when each batch was left out in turn (Fig. 4c), and forecast-encompassing regression added only 0.02 pp (−0.001 to 0.044) to *B*_syn_ on *y* (Fig. 4d).

**Fig. 4.**
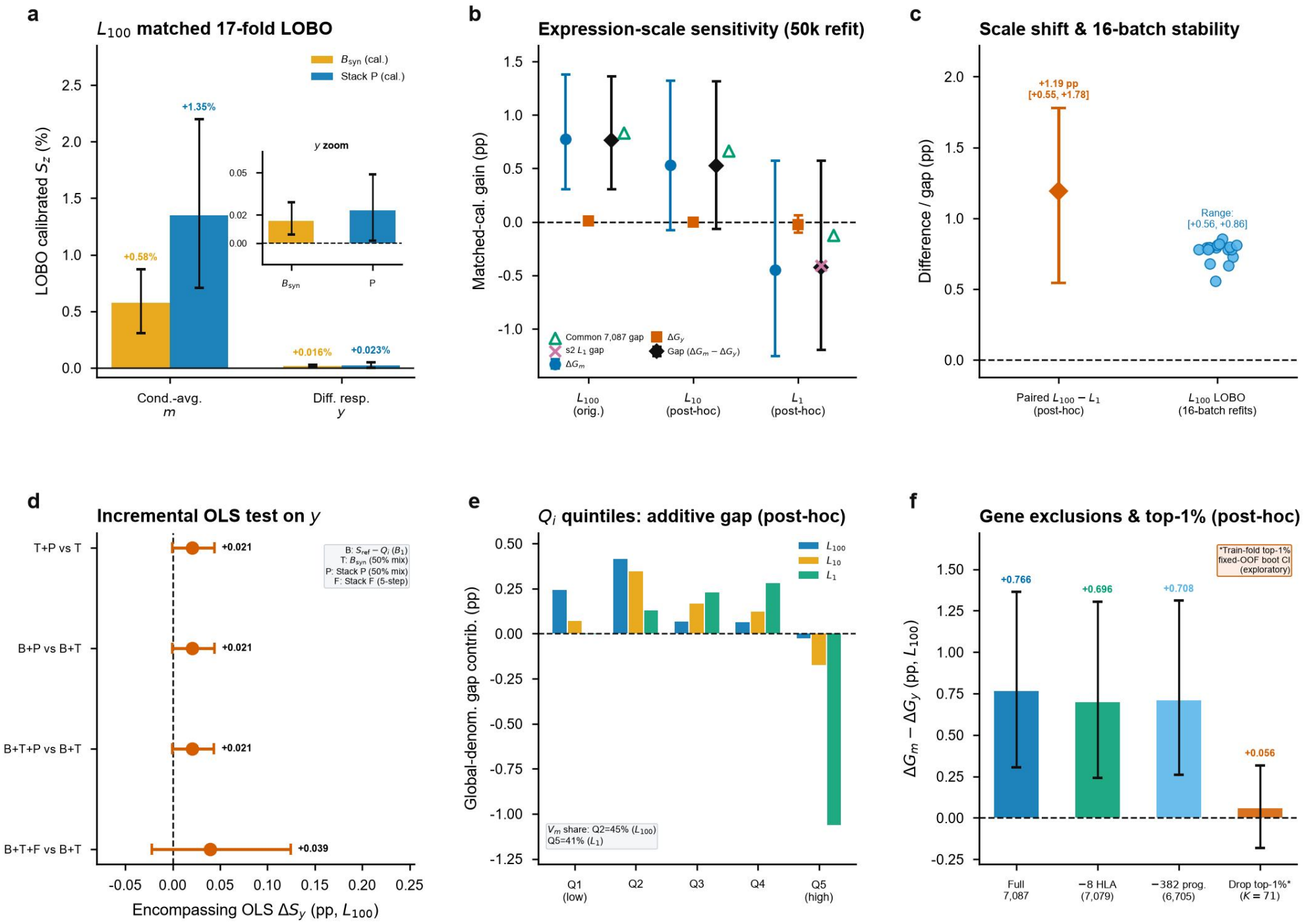
After matched calibration, the remaining advantage lies in expression level and depends on expression scale. a, Native *L*_100_ 17-fold LOBO calibrated *S*_*m*_ and *S*_*y*_ (%) for *B*_syn_ and Stack P (50% mix; 50,000-draw refitted batch-bootstrap 95% CIs; inset zoom +0.023% versus +0.016%). b, Expression-transform sensitivity showing Δ*G*_*m*_, Δ*G*_*y*_, and Δ*G*_*m*_−Δ*G*_*y*_ across *L*_100_,*L*_10_, and *L*_1_ (50,000-draw shared-weight refit CIs), overlaid with common-7,087 gaps (green triangles) and seed-2 *L*_1_ gap (purple cross). c, Paired native *L*_100_−*L*_1_ gap difference (+1.19 pp, +0.55 to +1.78 pp) beside 17 leave-one-batch-out 16-batch *L*_100_ refits (+0.56 to +0.86 pp). d, Unclipped LOBO encompassing OLS incremental Δ*S*_*y*_ over arithmetic predictors (*L*_100_; B denotes raw reference subtraction *S*_ref_−*Q*_*i*_, T denotes 50%-mixed *B*_syn_, P denotes 50%-mixed Stack P seed 1, and F denotes raw 5-step Stack F seed 1). e, Additive contributions of baseline *Q*_*i*_ abundance quintiles (*Q*_1_–*Q*_5_) to Δ*G*_*m*_−Δ*G*_*y*_ across scales, normalized by total variance. f, Full-space refitted exclusions (-8 *HLA* genes, -382 program genes) beside the within-fold top-1% (*K*=71) screening diagnostic (+0.766 to +0.056 pp; *L*_100_; bootstrap CI conditional on fold-specific selections and slopes; Methods).

**Fig. 5.**
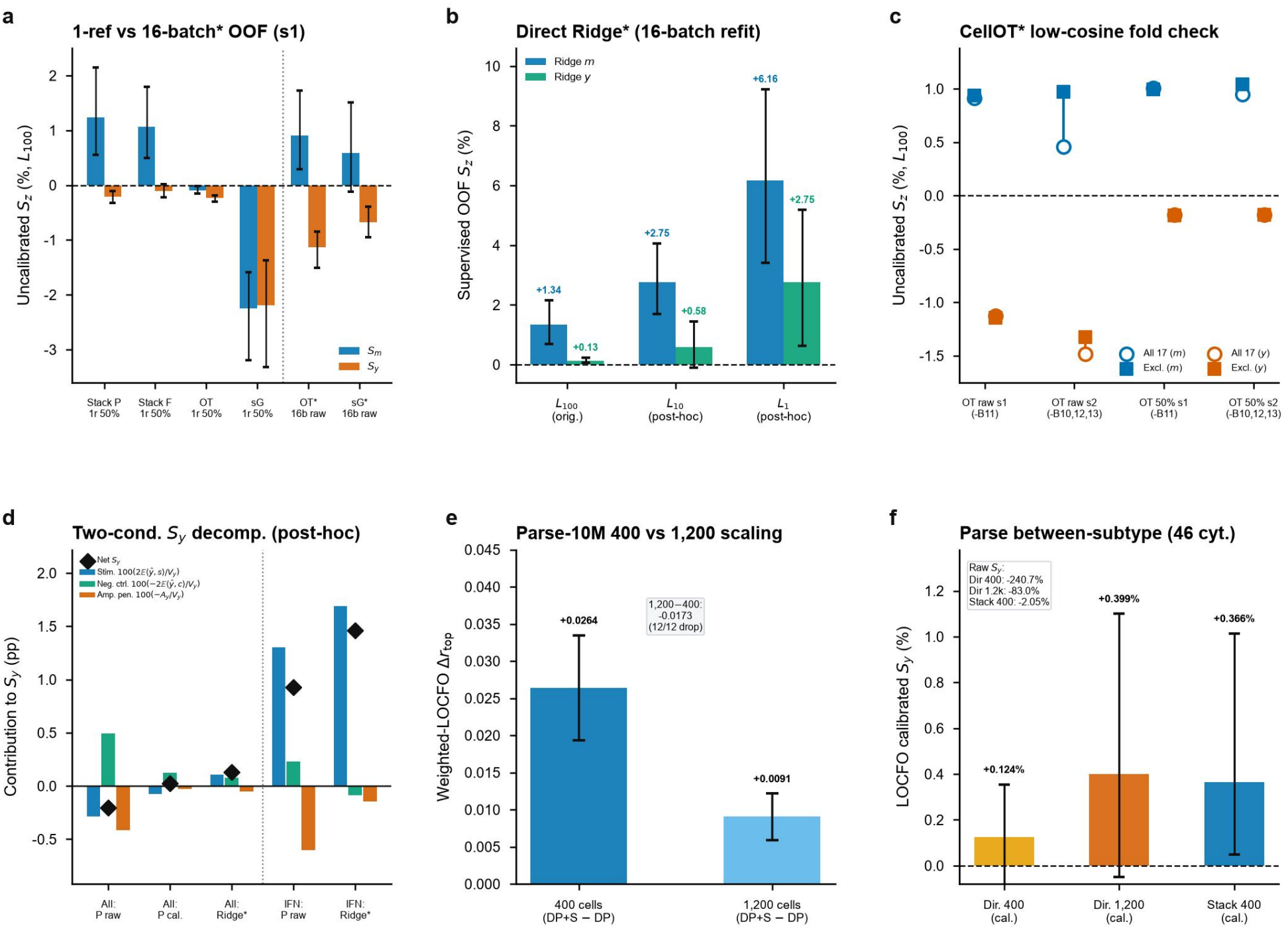
Direct supervision recovers a small donor-response signal that other architectures miss. a, Single-reference (*d*_ref_, 50% mix) versus 16-batch uncalibrated out-of-fold (raw, asterisks; exploratory cross-model comparison, Methods) *S*_*m*_ and *S*_*y*_ under *L*_100_ (seed 1; 50,000-draw fixed-prediction batch-bootstrap 95% CIs). b, Direct supervised kernel ridge refitted via nested 17-fold/16-fold CV at *L*_100_,*L*_10_, and *L*_1_ (native scale; 16-batch training budget). c, Seed-specific CellOT low-cosine fold exclusion sensitivity (*L*_100_; all 17 folds open circles; excluded filled squares: B11 in seed 202601; B10, B12, and B13 in seed 202602). d, Two-condition decomposition *S*_*y*_=100(2*E*⟨ *ŷ,s*⟩/*V*_*y*_)+100(−2*E*⟨ *ŷ,c*⟩/*V*_*y*_)+100(−*A*_*y*_/*V*_*y*_) on all 7,087 genes and *HALLMARK_INTERFERON_ALPHA_RESPONSE* (*L*_100_; black diamonds show net *S*_*y*_). e, Parse-10M 400- versus 1,200-cell joint reference-and-query scaling (weighted-NNLS LOCFO Δ*r*_top_ for DPS minus DP across 12 representative cytokines, one per family; Methods). f, Parse-10M 46-cytokine between-subtype calibrated *S*_*y*_ (%) with raw penalties inset.

The expression-level advantage, but not the response result, depended on the evaluation scale (Fig. 4b and Extended Data Table 1). Δ*G*_*m*_ fell to +0.53 pp under *L*_10_ and to −0.45 pp under *L*_1_, both with intervals including zero, whereas Δ*G*_*y*_ stayed within 0.03 pp of zero at every scale; the paired *L*_100_−*L*_1_ change in Δ*G*_*m*_ was +1.22 pp (0.58–1.83). Gene abundance explains this dependence. *L*_100_ placed 66% of the variance in *m* in the two lowest baseline-abundance quintiles, whereas *L*_1_ moved 41% into the highest quintile, where Stack’s contribution was negative (−1.06 pp; Fig. 4e and Supplementary Table 2). The advantage also depended on a small number of influential genes: excluding the top 1% of genes, ranked within each training fold, reduced the gap from +0.77 to +0.06 pp (Fig. 4f and Supplementary Table 3). No annotated gene list accounted for it, because removing all eight *HLA* genes or all 382 functional-program genes left about +0.70 pp. Once magnitude is matched, Stack’s remaining advantage lies in expression level, and its size depends on which genes the expression scale emphasizes.

### Supervised ridge recovers a small donor-response signal

We next asked whether other architectures or more training data change this picture (Fig. 5a–c and Extended Data Table 3). With the same single-reference input, neural optimal transport (CellOT^15^) and a variational generative model (scGen^20^) scored below zero difference on both *m* and *y*. In an exploratory comparison of models trained on 16 batches, uncalibrated out-of-fold CellOT and scGen predictions improved *m* after 50% reference mixing (*S*_*m*_ = +0.80% to +1.00% across models and seeds) but remained negative on *y* (−0.18% to −0.11%), and excluding unstable CellOT folds did not change this (Fig. 5c). By contrast, linear-kernel ridge regression fitted directly to donor contrasts from resting expression, with nested batch-grouped cross-validation, achieved positive *S*_*y*_ at every scale: +0.13% (0.05–0.23%) at *L*_100_, +0.58% (interval including zero) at *L*_10_ and +2.75% (0.62–5.18%) at *L*_1_ (Fig. 5b). Ridge minimizes error on the contrast itself, whereas CellOT and scGen learn to transport cell distributions. This comparison therefore shows that a small donor-response signal can be recovered from resting profiles when the training objective targets it, not that linear models are generally superior.

Splitting *y* into its stimulated and unstimulated parts showed where each model’s alignment came from (Fig. 5d and Extended Data Table 2). Across all genes, Stack P aligned with unstimulated rather than stimulated donor differences (+0.50 versus −0.29 pp), whereas ridge aligned positively with both (+0.08 and +0.11 pp). Within the interferon-alpha program, both models aligned positively with stimulated differences (+1.30 and +1.69 pp).

Additional cohorts showed the same limits (Extended Data Figs. 1–3 and Supplementary Table 1). We analysed CytoSig v3^27^, Parse-10M^28^, lupus PBMCs^29^ and 11 primary MSC cohorts^30–36^ (CytoSig v3: 718 studies from 573 laboratories, laboratory-isolated cross-validation^37^, no overlap with scBaseCount^38^). In Parse-10M, increasing both reference and query cells from 400 to 1,200 per stratum reduced Stack’s added value over direct transfer and pooled predictors in all 12 cytokine families (top-200 correlation change −0.017, 95% CI −0.022 to −0.013; Fig. 5e). Between-subtype response contrasts across 46 cytokines again moved from strongly negative raw skill to small positive values after calibration (Fig. 5f). A small donor-response signal is thus recoverable when it is targeted directly, and in this design additional measured cells reduced rather than increased the value added by in-context inference.

### Interferon genes carry repeatable donor response differences

We then asked how much of the donor-response signal is measurable at all, because a weak signal would limit any model. We split cells from the same culture into two disjoint halves and measured the share of contrast variance that replicated between them. In 60 donors with sufficient cells, doubling the half size from 128 to 256 cells raised the repeatable share of *y* from 1.9% to 4.0%, compared with 7.1% to 12.4% for *m* (Fig. 6a). Stack P’s split-half skill on *y* stayed negative at both depths, and across 20 random 128-cell splits of all 89 donors it was positive for *c, s* and *m* in every split but for *y* in none (Extended Data Fig. 4d). At these cell depths, donor differences in response were dominated by sampling variation, and Stack did not capture the part that replicated.

**Fig. 6.**
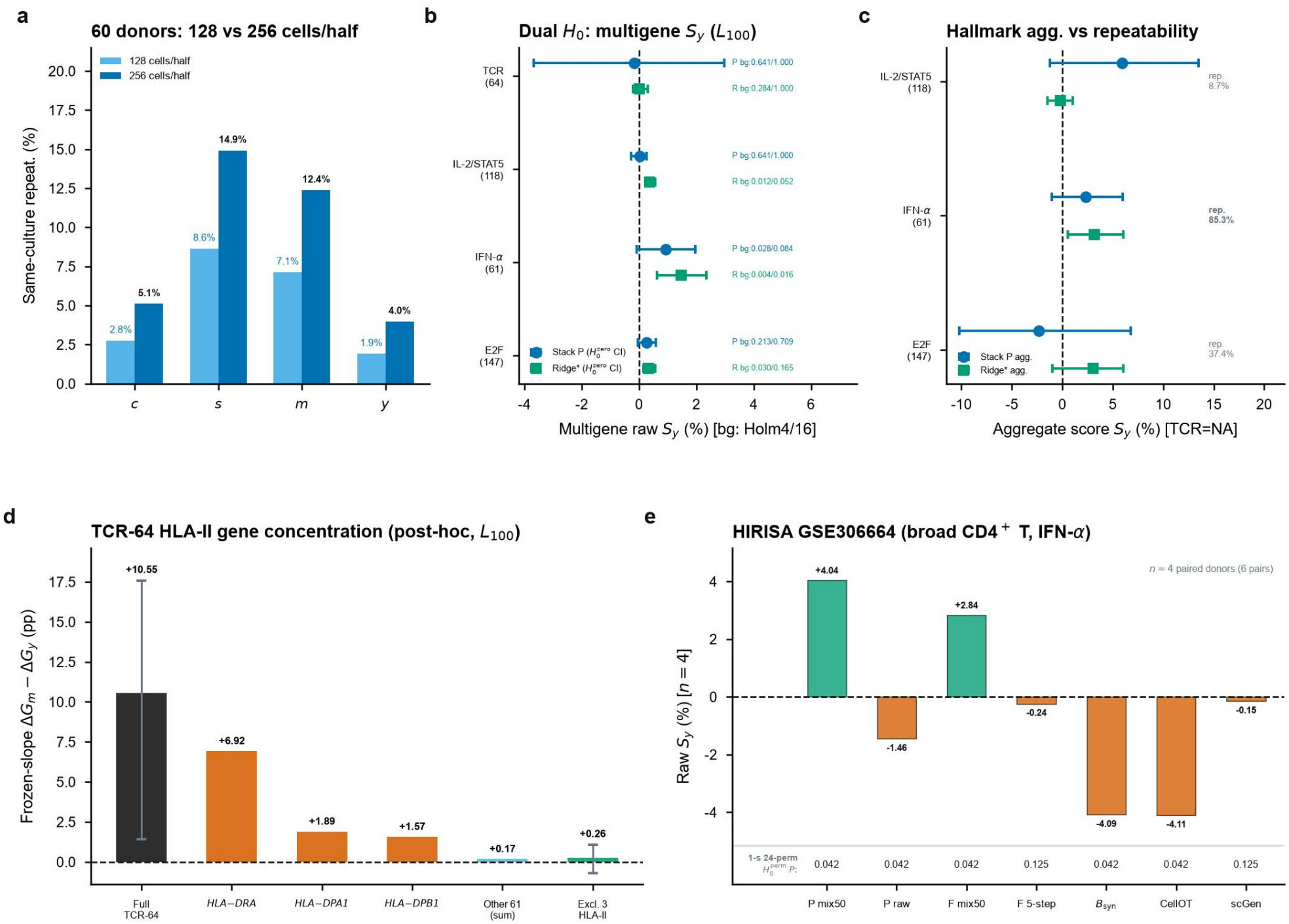
Donor response differences are weakly repeatable except in interferon-response genes. a, Paired within-culture split-cell repeatability among the 60 donors with sufficient cells (128 versus 256 cells per half within the same culture batch). b, Multigene raw *S*_*y*_ (%) for the four MSigDB Human v2026.2.Hs programs (repeatability evaluated at 128 + 128 cells across all 89 donors) showing 50,000-draw batch-bootstrap 95% CIs 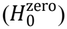 alongside two-sided *Q*_*i*_-matched background Holm-4/Holm-16 *P* values ( 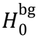, right text; *IL-2/STAT5* Ridge Holm-16 = 0.052). c, Directional Hallmark aggregate-score *S*_*y*_ (%) (TCR excluded as NA) paired with aggregate within-culture repeatability (right annotations). d, Per-gene additive contributions inside *REACTOME_TCR_SIGNALING* (64 genes, frozen global slopes, *L*_100_) showing concentration in *HLA-DRA* (+6.92 pp), *HLA-DPA1* (+1.89 pp), and *HLA-DPB1* (+1.57 pp) and joint exclusion (+0.26 pp; error bars on full TCR-64 and excl.-3 show 50,000-draw batch-bootstrap 95% CIs). e, Exploratory external evaluation in four paired HIRISA donors (GSE306664, single experimental batch EXP-00756; *n*=4, 6 undirected pairs) following IFN-alpha stimulation of broad CD4+ T cells. Queries came from unstimulated cells in PC. Observed responses were paired differences within PD. Bars show uncalibrated between-donor differential-response skill (*S*_*y*_, %) across seven single-reference prediction strategies. Exact one-sided permutation *P* values for *D*_*y*_ against 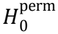 are shown below each bar across all 24 donor-label permutations.

We next asked whether any biological program departs from this pattern. We evaluated four MSigDB programs^39,40^ against 1,000 background gene sets matched for baseline abundance and detection (Fig. 6b,c, Extended Data Fig. 6a,b and Extended Data Table 4). The interferon-alpha response program (61 genes), which varies between individuals even without interferon stimulation^41^, stood out. Of its differential-response variance, 25.3% replicated across halves, compared with about 2% across all genes, and ridge predicted it from resting expression (*S*_*y*_ = +1.46%, 95% CI 0.64– 2.34%; Holm-adjusted *P*=0.016 across 16 tests against matched background). Calibrated Stack P was modestly positive (+0.34%, 0.08–0.65%), whereas the interval for uncalibrated Stack P included zero. IL-2–STAT5 and E2F target programs showed smaller ridge skill (+0.38% and +0.33%).

The TCR signalling set showed how few genes can create an apparent pathway effect. Its +10.5 pp gap between expression-level and response gains (Holm-adjusted *P*=0.028 across 16 tests) came mainly from three HLA class II genes, *HLA-DRA, HLA-DPA1* and *HLA-DPB1*, and fell to +0.26 pp (−0.69 to 1.06) when they were removed (Fig. 6d). This concentration was specific to the 64-gene set, because removing all *HLA* genes from the full gene space changed the gap little (Fig. 4f), and our data cannot separate whether it reflects cell-state composition, residual batch effects or donor biology. In an external cohort of four donors from one experimental batch stimulated with interferon-alpha (HIRISA, GSE306664; Fig. 6e), at 50% reference mixing, uncalibrated Stack P (+4.04%; exact permutation *P*=0.042) and Stack F (+2.84%) had positive differential-response skill whereas *B*_syn_, CellOT and scGen did not, although four donors from a single batch cannot provide independent confirmation. Interferon-response genes are therefore the most tractable target for individualized prediction in these data, and pathway-level claims should be checked gene by gene.

## Discussion

Our results separate two abilities that benchmarks of virtual-cell models usually measure together: reproducing the response to a stimulus and resolving how individuals differ in that response. In primary human T cells, the models we tested captured the shared activation program and donor differences in expression level, but not donor differences in the response itself. The largest apparent gain, Stack’s improvement over an input-matched arithmetic baseline, reflected a correction of prediction size rather than better information about which donor responds more strongly. Claims that a model predicts individual responses therefore need to be tested on between-donor response contrasts rather than inferred from per-donor accuracy.

The biology of the system helps explain why expression level is easier to predict than response. After 16 h of anti-CD3/CD28 stimulation, naive CD4+ T cells from all donors engage a common activation program, so the donor-specific part of each response is small relative to the shared part. Donor deviations in response combine differences in activation kinetics, cell-state composition, tonic signalling and technical sampling, and at a few hundred cells per condition only a few per cent of this variation replicated within the same culture. Donor differences in expression level were about three times more repeatable and are partly present in the resting profile that models receive as input, which makes them the easier signal to learn. The interferon-alpha program was the exception. Expression of interferon-stimulated genes varies between healthy individuals^41^, and in our data the response of this program to T-cell activation was both repeatable and partly predictable from resting expression. Pre-existing interferon tone may therefore shape how a donor’s T cells respond to activation, a hypothesis that could be tested by measuring interferon signalling before stimulation.

These findings are compatible with reports that models transfer stimulation responses to unseen donors, including CellOT in primary CD4+ T-cell activation^16^. Within-donor correlations and energy distances retain the stimulation program shared across individuals, whereas pairwise donor contrasts remove it; a model can therefore recover the response of an unseen donor well while adding little about how that donor differs from others. Our analysis extends earlier observations that systematic variation inflates accuracy and that simple baselines are hard to beat^6,7^ from perturbations to individuals. Differences in cohort selection, gene space and training protocol preclude direct numerical comparison between studies, which is a further reason to report both quantities.

Three methodological points follow. First, baselines must be compared after the same magnitude calibration, because an uncalibrated baseline that overestimates donor differences makes any model that shrinks its predictions appear better. Second, the expression scale is part of the result: moving from *L*_100_ to *L*_1_ shifted weight towards highly expressed genes, raised the correlation of a donor-blind predictor from 0.69 to 0.88, reversed the contribution of *HLA-DRA* and made the calibrated expression-level advantage indistinguishable from zero. Third, the training objective matters. Ridge, fitted to donor contrasts, recovered a small signal that distribution-matching models did not, and in Parse-10M additional measured cells reduced rather than increased the value added by Stack. Objectives that target donor contrasts, or training data with paired measurements from many donors, may therefore help more than larger reference sets alone.

Our study has limitations. The primary analysis used one cohort, one cell type, one stimulus and one 16 h time point, with 89 donors in 17 parallel batches selected by cell-count filters, so the values reported here should not be taken as general constants. Single-reference predictions used one fixed reference donor. CellOT and scGen were trained by us under finite budgets, and CellOT showed fold-level instability, so their absolute scores are weaker evidence than the input-matched comparison of Stack with its arithmetic baseline. Donor differences in cell-state composition cannot be separated from regulatory differences in these data. The external interferon check comprised four donors from one batch without confirmed independent blood draws, and same-culture repeatability bounds neither longitudinal nor clinical prediction.

For users of virtual-cell models, the evidence supports different conclusions for different tasks. Predicting the typical response of a cell type to a stimulus is already well served, since even a donor-blind predictor reaches high within-donor correlation. Predicting donor differences in post-stimulation expression level is partly achievable from resting profiles. Ranking donors by the strength of their response, for example when selecting donors for cell-based products or anticipating individual immune responses, is not supported by the models we tested and would require validation on repeatable donor contrasts in independent cultures. Benchmarks that claim individualized prediction should report average response, post-stimulation state and between-donor differential response separately, compare donor contrasts with zero-difference and input-matched baselines after equivalent calibration, report direction and magnitude separately, test sensitivity to expression scale and influential genes, and state how repeatable the target is at the cell depth used^6– 8,16,42^.

## Online Methods

### Public datasets and cohort composition

The primary cohort input used in all analyses of Soskic et al.^14^ was the Trynka Lab publicly released QC-filtered Phase-2 matrix (https://trynkalab.cog.sanger.ac.uk/3obj/phase2_data_qced_cells_cellCycleScored.mtx.gz), comprising 106 Phase-2 donors, 713,403 QC-filtered cells, and 23,537 gene features across 142 multiplexed pools. This processed release differs from the 119 recruited individuals and 655,349 trajectory-filtered cells reported in Soskic et al.^14^ and from controlled-access raw data at the European Genome-phenome Archive (EGAD00001008197 scRNA-seq, study EGAS00001003479; EGAD00010002291 genotypes, unused here).

Cohort attrition for CD4_Naive 16 h parallel culture progressed as follows (Extended Data Table 5): 119 recruited in the original study, 106 present in the public Phase-2 QC matrix, 102 donors supporting three disjoint 256-cell bags (5 in the held-out reference batch plus 97 evaluation donors), and 94 donors supporting four disjoint 256-cell bags with at least 204,800 raw UMIs per bag (5 in the held-out reference batch plus 89 evaluation donors). Each evaluation donor’s four disjoint 256-cell subsets 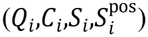 were drawn without replacement using deterministic SHA-256 seeding (seed 20261220). The 7,087 evaluated genes represent the exact intersection of the 23,537 cohort unique genes, 15,012 Stack output features, and the 7,112-gene public benchmark panel. Eighteen complete exchange groups (defined by identical culture batch plus identical unstimulated and stimulated library assignments) nested inside 17 culture batches generated 183 undirected (366 directed) eligible within-group donor pairs.

Secondary resources comprised CytoSig v3^27^ (718 studies grouped into 573 laboratories; 169 studies across 146 laboratories in laboratory-isolated five-fold resting CV^37^; zero overlap with 372 GEO SRA accessions in scBaseCount^38^), Parse-10M^28^ (12 donors, 8 immune subtypes, 46 new and 5 prior cytokines, disjoint 1,600-cell PBS pool), lupus PBMCs GSE96583^29^, 11 primary MSC cohorts^30–36^ (GSE165811 restricted to three acutely stimulated donors; Extended Data Figs. 1–3 and Supplementary Notes 2 and 3), and HIRISA GSE306664. In HIRISA, we analyzed broad CD4+ T cells from five donors in one experimental batch (EXP-00756). Both pools (PC and PD) contained unstimulated and IFN-α-stimulated cells. One donor present only in PC provided both reference conditions. For each of the other four donors, unstimulated cells from PC served as the query. We calculated the observed response by subtracting unstimulated from IFN-α-stimulated expression within PD for the same donor. The pools had distinct FIX libraries, barcodes and wells. We used 1,200 cells per donor, pool and condition and evaluated six donor pairs across 6,899 genes. Whether the pools came from independent blood draws remains unknown (Extended Data Fig. 5c,d).

### Fixed reference selection, Stack protocols, and arithmetic baseline

We selected *d*_ref_ from metadata before model evaluation: the smallest culture batch containing at least three four-bag-eligible donors in both CD4_Naive and CD4_Memory served as the held-out five-donor reference batch, and its lexicographically first qualified donor served as anonymous fixed reference *d*_ref_ and was excluded from all test evaluations.

In-context predictions used arcinstitute/Stack-Large-Aligned@b09f085dac03d170b078a5c72f550ae93686e544 with negative-binomial mean decoding (mean_preds overriding stochastic count sampling). Three single-reference predictors were constructed per evaluation donor *i*:

- Protocol P (Stack P): synthetic stimulated prompt formed per cell in ln(1+CP10k) space as max(*q*_lg_+*s*_lg_[π]−*c*_lg_[π],0) using the paired 256-cell permutation π, inverted via expm1, rescaled per cell to the paired stimulated reference library size *s*_lib_[π], run for one forward generation step (1 MD step), and paired with an unstimulated control prompt run (*Q*_*i*_ to *Q*_*i*_).
- Protocol F (Stack F): real reference state prompts (*S*_ref_ and *C*_ref_) run for five generation steps (5 MD steps).
- Input-matched arithmetic baseline (*B*_syn_): per-cell CP10k normalization across 15,012 genes, pairing each donor’s 256 unstimulated input cells *Q*_*i*_ with the 256 reference control (*C*_ref_) and stimulated (*S*_ref_) cells via the identical fixed permutation π, applying max(0,*q*_lg_+*s*_lg_[π]−*c*_lg_[π]) in ln(1+CP10k) space, inverting via expm1, rescaling each synthetic row to match the paired reference stimulated cell’s library size *s*_lib_[π], renormalizing each synthetic cell to CP10k, and averaging across all 256 cells (using donor *Q*_*i*_ linear-CP10k mean as the control state), followed by 50% pre-log linear-CP10k mixing with reference means *S*_ref_ and *C*_ref_.

Pre-log reference mixing combined raw predicted linear-CP10k expression with fixed reference linear-CP10k expression before applying any logarithmic evaluation transform: *x*^mix^=0.5 *x*^pred^+0.5 *x*^ref^, followed by *L*_*c*_(*x*^mix^) (full 0%–100% mixing grid in Extended Data Fig. 5a).

### Pairwise weighting, contrast metrics, and decompositions

For every eligible pair (*i,j*) in exchange group *g* (*n*_*g*_≥2), gene-level squared differences and inner products were averaged equally across all *G* evaluated genes, then averaged equally across donor *i*’s eligible partners, and finally averaged equally across all *n*=89 evaluation donors (batch-equal and query-depth sensitivities in Extended Data Fig. 4e; 32-D PCA-Monge linear optimal transport baseline in Extended Data Fig. 4f). Letting *z*∈{*c,s,m,y*} denote a pairwise contrast, zero-difference error *V*_*z*_=E ‖*z*‖^2^, predicted energy 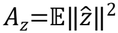, and unstandardized alignment inner product 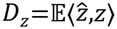 satisfy *U*_*z*_=2*D*_*z*_−*A*_*z*_ and *S*_*z*_=100*U*_*z*_/*V*_*z*_. For paired responses (*R*_*i*_,*R*_*j*_) and predictions 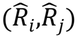 with pair-midpoint prediction 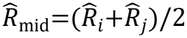, matched (MSE_own_), swapped (MSE_swap_), and midpoint (MSE_mid_) mean squared errors satisfy MSE_swap_−MSE_own_=*D*_*y*_ and 4(MSE_mid_−MSE_own_)=*U*_*y*_. For dataset-wide standardized inner product 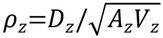 (distinct from donor-level Pearson *r*) and relative magnitude 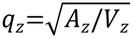, completing the square yields 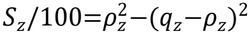 (positive skill requires *ρ*_z_ >0 and 0<*q*_*z*_ <2 *ρ*_*z*_ ), enabling 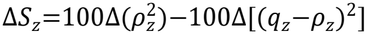 alongside Δ*U*_*z*_ =2Δ*D*_z_ −Δ*A*_*z*_ . For predictors with zero contrast energy, standardized directional agreement is undefined and differential-response skill is zero whenever the observed contrast energy is positive. Group-centering equivalence 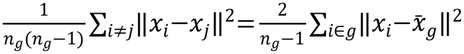 and cross-contrast identity *U*_*s*_+*U*_*c*_=2*U*_*m*_+*U*_*y*_/2 hold identically for complete exchange groups (*n*_*g*_≥2; Supplementary Note 1). Condition-specific alignment expanded *y*=*s*−*c* into *S*_*y*_=100[2*E*⟨ *ŷ,s*⟩−2*E*⟨ *ŷ,c*⟩−*A*_*y*_]/*V*_*y*_.

### Model comparisons, calibration, and resampling

The sole prespecified primary comparison evaluated uncalibrated predictions from single-reference Stack P (seed 1) and the input-matched arithmetic baseline *B*_syn_ (both with 50% reference mixing) for differential response *y* under native *L*_100_ (Extended Data Table 3, first row). In a separate exploratory analysis of models trained on 16 batches (ridge, CellOT and scGen), we compared first-stage predictions on held-out batches before calibration. We examined expression scale, direction and magnitude, gene influence and condition-specific contributions in post hoc sensitivity analyses (Supplementary Note 6). Matched calibration fitted separate scalar slopes *a*_*m*_ (for *m*) and *b*_*y*_ (for *y*) in 17-fold LOBO cross-validation, computing 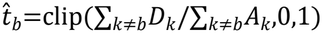 on the 16 training batches. Because LOBO calibration fits scalar slopes on out-of-fold responses from the 16 training batches, calibrated evaluations are reported as secondary analyses testing whether raw differences persist after magnitude matching; for 16-batch neural models, second-stage calibration introduces indirect fold dependencies and is treated as exploratory (Extended Data Fig. 4a; fold slopes in Extended Data Fig. 5b). Single-reference inference (*d*_ref_, unlabeled) was kept separate from calibrated evaluations and from 16-batch neural or ridge models.

We resampled culture batches for confidence intervals and donor labels within exchange groups for permutation tests. Restricted permutation *p* values for *D*_*y*_ were one-sided (≥*d*_obs_), permuting donor labels within the 18 exchange groups (50,000 draws in Soskic; exact 24 permutations in HIRISA) to test 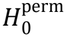. Standard two-sided 95% bootstrap CIs used the 2.5% and 97.5% empirical percentiles across culture-batch resamples, whereas four-target Bonferroni-adjusted 95% CIs across (*c,s,m,y*) used the 0.625% and 99.375% percentiles. Batch resampling used 5,000 draws for the uncalibrated native *L*_100_ paired comparisons in the top subtable of Extended Data Table 3 and four-target Bonferroni-adjusted CIs, and 50,000 draws with matched SHA-256-seeded batch weights across expression transforms, normalizations, decompositions, gene exclusions, and pathway comparisons. Fixed-prediction bootstrap CIs hold predictions and slopes constant, whereas refitted-calibration CIs recompute scalar slopes inside every resample.

In Parse-10M (12 donors split into four-donor Block A for weight estimation, Block B for empirical references, and Block C for evaluation against a disjoint 1,600-cell PBS control pool), we conducted two analyses. First, symmetric cell-budget scaling evaluated 12 representative cytokines (one cytokine per family selected from Block-A reliability). At 400- and 1,200-cell per-stratum caps, leave-one-cytokine-family-out (LOCFO) weighted non-negative least squares (NNLS; Block-A weights |Δ_*A*_|/∑|Δ_*A*_|^3^) compared DP (the weighted-NNLS combination of matched-subtype direct transfer D and cross-subtype pooled prediction P) against DPS (which adds matched-subtype Stack prediction S), quantifying Δ*r*_top_=*r*_top_(DPS)−*r*_top_(DP) with 5,000 family-bootstrap draws. Because moving from 400 to 1,200 cells simultaneously increases Block-B reference cells and Block-C query cells, this experiment evaluates joint reference-and-query scaling and cannot identify the causal effect of increasing reference cell count alone. Second, between-subtype differential response contrasts 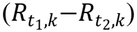 were evaluated across all 46 qualified new cytokines (12 families, calibration refitted inside each family bootstrap), with five prior cytokines (three families) summarized descriptively (Extended Data Figs. 2f and 5e,f and Supplementary Table 1).

### Split-cell repeatability and functional-program matching

Within-culture split-cell repeatability compared disjoint halves (*z*_1_,*z*_2_) via 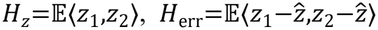, and exact identity 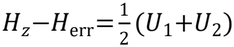, normalizing repeatable variance share by 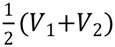 following Spearman-Brown attenuation logic^43,44^. Functional-program repeatability used 128 + 128 cells per condition across all 89 donors, whereas the paired 128- versus 256-cell depth comparison was restricted to the 60 surplus donors (16 batches) with sufficient cells; 20 repeated 128-cell splits were additionally evaluated across all 89 donors (Extended Data Fig. 4d).

The four MSigDB Human v2026.2.Hs gene sets^39,40^ (*REACTOME_TCR_SIGNALING* M15381, 64/111; *HALLMARK_IL2_STAT5_SIGNALING* M5947, 118/199; *HALLMARK_INTERFERON_ALPHA_RESPONSE* M5911, 61/97; *HALLMARK_E2F_TARGETS* M5925, 147/200) yielded 382 unique genes and 6,705 background genes (maximum pairwise Jaccard 0.023). For each program, 1,000 size-matched control sets were drawn without replacement from the 6,705-gene pool matching on unstimulated input *Q*_*i*_ mean *L*_100_(*Q*_*i*_) expression and donor detection rate (*Q*_*i*_>0.1 CP10k) without using post-stimulation data (all |SMD|≤0.067 for expression and ≤0.028 for detection). For each statistic, we measured the absolute distance of the observed value and each control value from the median of the 1,000 control values. The resulting two-sided empirical *P* values tested 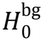 (with per-metric 4-program Holm and unified 16-test Holm adjustments), complementing batch-bootstrap CIs testing 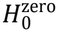. Directional aggregate scores were restricted to the three Hallmark sets (TCR = NA; Extended Data Fig. 6a–c and Supplementary Note 5).

### Normalization regimes, expression transforms, ridge CV, and gene influence

Native normalization preserved archived CP10k scaling (Soskic and Stack normalized across 15,012 genes then sliced to 7,087; CellOT and scGen renormalized inside 7,087). Common-7,087 normalization rescaled every aggregated linear-CP10k row to sum to 10,000 inside the exact 7,087 genes after fixed mixing and prior to log transformation. Expression-transform sensitivity applied *L*_100_(*x*)=log_2_(1+100*x*) (primary scale), *L*_10_(*x*)=log_2_(1+10*x*), and *L*_1_(*x*)=log_2_(1+*x*) once to linear-CP10k matrices; response-only arrays already in log space were not transformed again.

Direct supervised linear-kernel ridge (centered *L*_*c*_(*Q*_*i*_) kernel, regularization grid λ ∈{0.01,0.1,1,10,100} scaled by the mean training kernel diagonal, ties broken toward larger λ) was refitted via nested 17-fold outer / 16-fold inner batch-grouped CV separately for all six (normalization, transform) regimes and both targets (*m,y*), computing 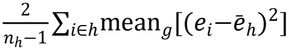 within each valid inner-validation exchange group (*n*_*h*_≥2) divided by the common inner-validation donor count. Regularization was selected by minimizing the sum of mean within-group pairwise prediction errors across inner validation groups. Final out-of-fold performance was evaluated with equal weight assigned to each donor.

Baseline abundance quintiles partitioned 7,087 genes by mean unstimulated *Q*_*i*_ linear CP10k into five equal-count bins (*Q*_1_–*Q*_5_) using additive contributions normalized by total variance summing to the full-space gap (within-quintile subset-denominator values in Supplementary Table 2). TCR-64 concentration computed per-gene additive contributions, leave-one-gene-out sensitivity, joint 3-gene HLA-II exclusion under frozen global slopes, and full-space refits excluding all 8 *HLA* genes (HLA-A, HLA-B, HLA-DMA, HLA-DPA1, HLA-DPB1, HLA-F, HLA-G, HLA-DRA; 7,079 kept) or all 382 program genes (6,705 kept). In the within-fold top-1% screening diagnostic (*K*=71; sensitivity *K*=70), genes were ranked and calibration slopes were refitted on the 16 training batches within each fold, and bootstrap intervals resampled held-out batch contributions conditional on the fold-specific selections and slopes (Extended Data Fig. 6d–f and Supplementary Tables 2 and 3).

### Neural-model training and hyperparameters

CellOT^15^ (bunnech/cellot@522d2b953da8ad244fcf36f64521487fdf763788; AE latent 50, hidden 256, ELU, Adam lr = 1e-3, weight decay 1e-5; four-layer ICNN [64, 64, 64, 64], softplus_W_kernels = False, softplus_beta = 1, std = 0.1, fnorm_penalty = 1.0, Adam lr = 1e-4, betas (0.5, 0.9), clip 5.0; schedules 120/64/1000/5 Soskic single-ref, 120/128/1000/5 HIRISA, 35/512/750/4 Soskic 16-batch) and scGen^20^ (scvi-tools 1.4.2, scgen 2.1.1; generative()[“px”]; schedules 80/64/8, 50/128/8, 30/512/6) ran on seeds 202601 and 202602 (fold seed *s*_fold_=*s*+1000+17*b*, OT seed *s*_fold_+101) with control-only upper capping (max(*p*_99.99_,10)×1.25, max 20,000 control cells) and CP10k renormalization. Neural models were trained and evaluated on NVIDIA L4 GPUs in Google Colab, and saved out-of-fold and single-reference predictions were analyzed locally on CPU (training fold diagnostics and normalization sensitivity in Extended Data Fig. 4b,c and Supplementary Note 4).

## Data availability

Public datasets analyzed are available from their original repositories: Parse-10M from Parse Biosciences (“10 Million Human PBMCs in a Single Experiment”, https://www.parsebiosciences.com/datasets/10-million-human-pbmcs-in-a-single-experiment/; CC BY-NC 4.0, credit Parse Biosciences and Oesinghaus et al., 2025), CytoSig v3 (https://doi.org/10.17632/4fyw6y3mg4.3; CC BY-NC 3.0), Dryad salivary-gland MSCs (https://doi.org/10.5061/dryad.9ghx3ffv4; CC0 1.0), NCBI GEO (GSE115149, GSE117837, GSE270461, GSE165811, GSE348230, GSE291956, GSE161761, GSE246340, GSE129165, GSE77814, GSE233063, GSE96583, and HIRISA GSE306664 under NCBI GEO and Allen Institute for Immunology non-commercial research terms), and GSEA-MSigDB Human v2026.2.Hs (CC BY 4.0). The Soskic et al.^14^ input matrix is the Trynka Lab public Phase-2 QC release (https://trynkalab.cog.sanger.ac.uk/3obj/phase2_data_qced_cells_cellCycleScored.mtx.gz; 5,211,165,392 bytes; SHA-256 7687c11b32cd55e10650635e3ea8ffd9059f36e76c4c295dbc59859e5eec9684); controlled-access raw data reside at EGA (EGAD00001008197, EGAD00010002291) and were not accessed or redistributed; no individual donor identifiers are redistributed. Source Data for the main and Extended Data figures are provided with this paper.

## Code availability

All analysis, evaluation, and plotting code (including the standalone evaluation module state_response_eval.py, unit tests, offline CPU statistical analysis scripts, direct supervised ridge refitting code, figure generation code plot_all_figures.py, and CUDA neural-model training and inference scripts) is archived on Zenodo at https://doi.org/10.5281/zenodo.25512679 (version 1.0.0; files restricted during peer review with a confidential reviewer access link provided to the editors and reviewers) and maintained on GitHub at https://github.com/zhenzhensiat/StateResponse (private during peer review); both will be made publicly available under the MIT License upon publication. Offline CPU scripts recompute the statistical tables and out-of-fold ridge predictions from de-identified aggregate inputs built from the public upstream datasets; 15 Extended Data panels summarizing upstream multi-cohort compendia and single-cell benchmarks (Extended Data Figs. 1a–f, 2a–e and 3a–d) are plotted from their Source Data tables.

## Acknowledgements

We thank the authors of the publicly shared primary immune, stromal, and CD4+ T-cell datasets and the developers of CytoSig v3, Parse-10M, MSigDB, State embedding (SE-600M), scGPT, Stack, CellOT, scGen, CellFlow, and Zo-1 for open research resources.

## Author contributions

Z.Z., M.Q., and P.W. conceived and designed the study. Z.Z. developed the evaluation module, curated public resources, executed all analyses, generated figures, and drafted the manuscript. N.C., S.D., C.X., and X.W. contributed to metadata verification, literature review, and critical revision. M.Q. and P.W. supervised the study and revised the manuscript.

## Extended Data

**Extended Data Table 1.**
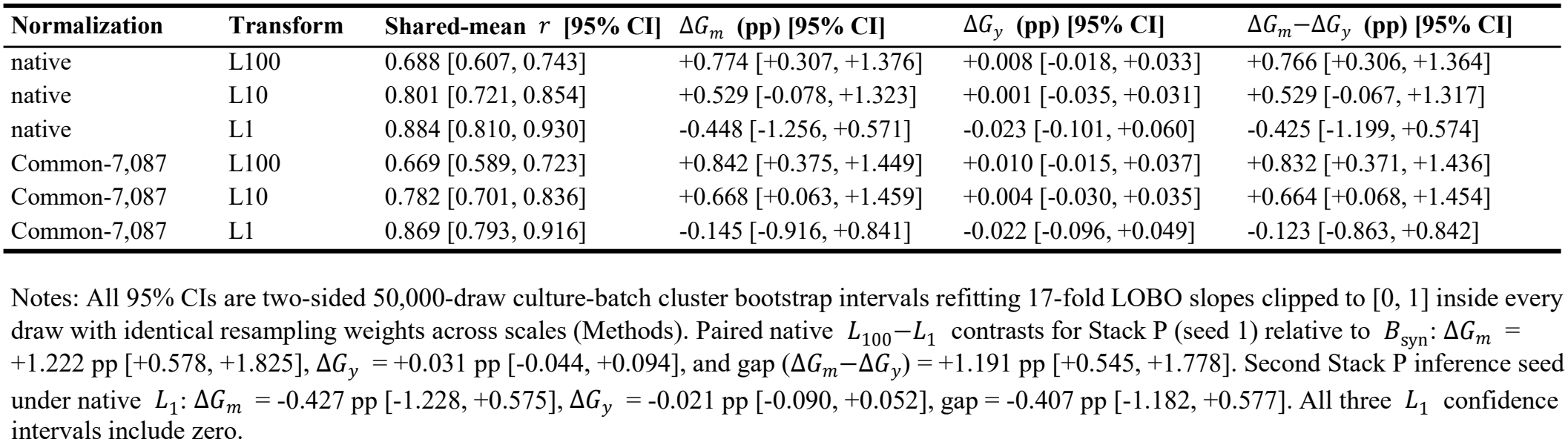
Expression-transform sensitivity of shared-mean correlation and matched-calibration gains.

| **Normalization** | **Transform** | **Shared-mean** *r* **[95% CI]** | Δ*G<sub>m</sub>* **(pp) [95% CI]** | Δ*G<sub>y</sub>* **(pp) [95% CI]** | Δ*G<sub>m</sub>*−Δ*G<sub>y</sub>* **(pp) [95% CI]** |
|---|---|---|---|---|---|
| native | L100 | 0.688 [0.607, 0.743] | +0.774 [+0.307, +1.376] | +0.008 [-0.018, +0.033] | +0.766 [+0.306, +1.364] |
| native | L10 | 0.801 [0.721, 0.854] | +0.529 [-0.078, +1.323] | +0.001 [-0.035, +0.031] | +0.529 [-0.067, +1.317] |
| native | L1 | 0.884 [0.810, 0.930] | -0.448 [-1.256, +0.571] | -0.023 [-0.101, +0.060] | -0.425 [-1.199, +0.574] |
| Common-7,087 | L100 | 0.669 [0.589, 0.723] | +0.842 [+0.375, +1.449] | +0.010 [-0.015, +0.037] | +0.832 [+0.371, +1.436] |
| Common-7,087 | L10 | 0.782 [0.701, 0.836] | +0.668 [+0.063, +1.459] | +0.004 [-0.030, +0.035] | +0.664 [+0.068, +1.454] |
| Common-7,087 | L1 | 0.869 [0.793, 0.916] | -0.145 [-0.916, +0.841] | -0.022 [-0.096, +0.049] | -0.123 [-0.863, +0.842] |

Notes: All 95% CIs are two-sided 50,000-draw culture-batch cluster bootstrap intervals refitting 17-fold LOBO slopes clipped to [0, 1] inside every draw with identical resampling weights across scales (Methods). Paired native *L*<sub>100</sub>−*L*<sub>1</sub> contrasts for Stack P (seed 1) relative to *B*<sub>syn</sub>: Δ*G<sub>m</sub>* = +1.222 pp [+0.578, +1.825], Δ*G<sub>y</sub>* = +0.031 pp [-0.044, +0.094], and gap (Δ*G<sub>m</sub>*−Δ*G<sub>y</sub>*) = +1.191 pp [+0.545, +1.778]. Second Stack P inference seed under native *L*<sub>1</sub>: Δ*G<sub>m</sub>* = -0.427 pp [-1.228, +0.575], Δ*G<sub>y</sub>* = -0.021 pp [-0.090, +0.052], gap = -0.407 pp [-1.182, +0.577]. All three *L*<sub>1</sub> confidence intervals include zero.

**Extended Data Table 2.** Standardized direction versus magnitude-mismatch and two-condition *S*_*y*_ decompositions.

| **Scale** | **Seed** | **Contrast** | **Raw** Δ*S<sub>z</sub>* **(pp)** | **Dir.** 100Δ(*ρ<sub>z</sub>*<sup>2</sup>) **(pp) [95% CI]** | **Mismatch drop (pp) [95% CI]** | 2Δ*D<sub>z</sub>* | −Δ*A<sub>z</sub>* |
|---|---|---|---|---|---|---|---|
| L100 | s1 | *y* | +6.603 | +0.0091 [-0.0127, +0.0362] | +6.594 [+6.227, +6.973] | -0.01031 | +0.14545 |
| L100 | s2 | *y* | +6.603 | +0.0087 [-0.0121, +0.0350] | +6.595 [+6.225, +6.974] | -0.01036 | +0.14549 |
| L10 | s1 | *y* | +6.028 | +0.0040 [-0.0202, +0.0375] | +6.024 [+5.594, +6.384] | -0.00246 | +0.02888 |
| L10 | s2 | *y* | +6.032 | +0.0037 [-0.0180, +0.0353] | +6.029 [+5.607, +6.378] | -0.00247 | +0.02891 |
| L1 | s1 | *y* | +6.462 | -0.0111 [-0.0626, +0.0741] | +6.473 [+5.598, +7.256] | -0.00042 | +0.00350 |
| L1 | s2 | *y* | +6.476 | -0.0115 [-0.0577, +0.0620] | +6.487 [+5.656, +7.240] | -0.00042 | +0.00351 |
| **Gene set (***L*<sub>100</sub>**)** | **Arm** | **CI mode** | **Stim.** 100(2𝔼⟨*ŷ*,*s*⟩/*V<sub>y</sub>*) **(pp)** | **Neg. ctrl.** 100(−2𝔼⟨*ŷ*,*c*⟩/*V<sub>y</sub>*) **(pp)** | **Amp. pen.** 100(−*A<sub>y</sub>*/*V<sub>y</sub>*) **(pp)** | **Net** *S<sub>y</sub>* **(%) [95% CI]** |  |
| All 7,087 | Stack P raw | fixed | -0.2883 | +0.4955 | -0.4140 | -0.207 [-0.325, -0.109] |  |
| All 7,087 | Stack P cal. | refit | -0.0742 | +0.1235 | -0.0259 | +0.023 [+0.002, +0.049] |  |
| All 7,087 | *B*<sub>syn</sub> raw | fixed | -0.9830 | +1.6940 | -7.5213 | -6.810 [-7.217, -6.424] |  |
| All 7,087 | Direct Ridge | fixed | +0.1090 | +0.0773 | -0.0535 | +0.133 [+0.054, +0.234] |  |
| IFN-*α* (61) | Stack P raw | fixed | +1.2997 | +0.2286 | -0.6028 | +0.925 [-0.079, +1.962] |  |
| IFN-*α* (61) | Stack P cal. | refit | +0.3202 | +0.0575 | -0.0373 | +0.340 [+0.082, +0.649] |  |
| IFN-*α* (61) | *B*<sub>syn</sub> raw | fixed | -2.3378 | +3.0624 | -6.9544 | -6.230 [-9.193, -3.750] |  |
| IFN-*α* (61) | Direct Ridge | fixed | +1.6923 | -0.0850 | -0.1452 | +1.462 [+0.637, +2.342] |  |

Notes: Both subtables are exact algebraic decompositions of the same predictions (50,000-draw culture-batch bootstrap; Methods). Top: *ρ<sub>z</sub>* is the dataset-wide standardized inner product; the direction term 100Δ(*ρ<sub>z</sub>*<sup>2</sup>) can be negative when *ρ<sub>z</sub>* decreases. Bottom: all three component columns include the factor of 100 so their sum equals *S<sub>y</sub>* in percentage points (pp); fixed resamples held-out batch contributions with predictions held fixed, whereas refit re-estimates the global 7,087-gene calibration slopes inside each draw.

**Extended Data Table 3.**
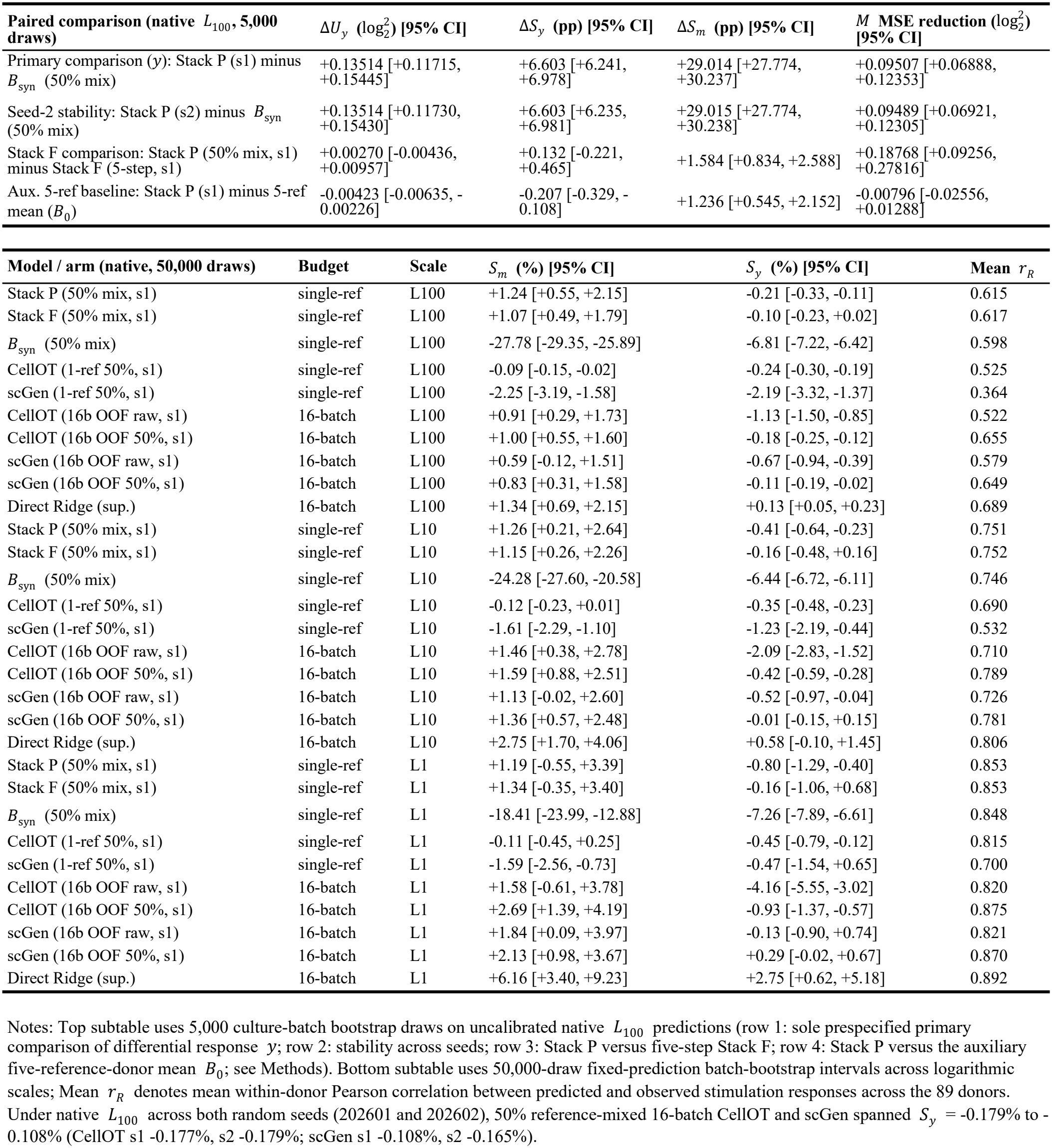
Primary paired comparison and complementary model evaluations.

| **Paired comparison (native** *L*<sub>100</sub>**, 5,000 draws)** | Δ*U*<sub>*y*</sub> **(**log<sub>2</sub><sup>2</sup>**) [95% CI]** | Δ*S*<sub>*y*</sub> **(pp) [95% CI]** | Δ*S*<sub>*m*</sub> **(pp) [95% CI]** | *M* **MSE reduction (**log<sub>2</sub><sup>2</sup>**) [95% CI]** |  |
|---|---|---|---|---|---|
| Primary comparison (*y*): Stack P (s1) minus *B*<sub>syn</sub> (50% mix) | +0.13514 [+0.11715, +0.15445] | +6.603 [+6.241, +6.978] | +29.014 [+27.774, +30.237] | +0.09507 [+0.06888, +0.12353] |  |
| Seed-2 stability: Stack P (s2) minus *B*<sub>syn</sub> (50% mix) | +0.13514 [+0.11730, +0.15430] | +6.603 [+6.235, +6.981] | +29.015 [+27.774, +30.238] | +0.09489 [+0.06921, +0.12305] |  |
| Stack F comparison: Stack P (50% mix, s1) minus Stack F (5-step, s1) | +0.00270 [-0.00436, +0.00957] | +0.132 [-0.221, +0.465] | +1.584 [+0.834, +2.588] | +0.18768 [+0.09256, +0.27816] |  |
| Aux. 5-ref baseline: Stack P (s1) minus 5-ref mean (*B*<sub>0</sub>) | -0.00423 [-0.00635, -0.00226] | -0.207 [-0.329, -0.108] | +1.236 [+0.545, +2.152] | -0.00796 [-0.02556, +0.01288] |  |
| **Model / arm (native, 50,000 draws)** | **Budget** | **Scale** | *S*<sub>*m*</sub> **(%) [95% CI]** | *S*<sub>*y*</sub> **(%) [95% CI]** | **Mean** *r*<sub>*R*</sub> |
| Stack P (50% mix, s1) | single-ref | L100 | +1.24 [+0.55, +2.15] | -0.21 [-0.33, -0.11] | 0.615 |
| Stack F (50% mix, s1) | single-ref | L100 | +1.07 [+0.49, +1.79] | -0.10 [-0.23, +0.02] | 0.617 |
| *B*<sub>syn</sub> (50% mix) | single-ref | L100 | -27.78 [-29.35, -25.89] | -6.81 [-7.22, -6.42] | 0.598 |
| CellOT (1-ref 50%, s1) | single-ref | L100 | -0.09 [-0.15, -0.02] | -0.24 [-0.30, -0.19] | 0.525 |
| scGen (1-ref 50%, s1) | single-ref | L100 | -2.25 [-3.19, -1.58] | -2.19 [-3.32, -1.37] | 0.364 |
| CellOT (16b OOF raw, s1) | 16-batch | L100 | +0.91 [+0.29, +1.73] | -1.13 [-1.50, -0.85] | 0.522 |
| CellOT (16b OOF 50%, s1) | 16-batch | L100 | +1.00 [+0.55, +1.60] | -0.18 [-0.25, -0.12] | 0.655 |
| scGen (16b OOF raw, s1) | 16-batch | L100 | +0.59 [-0.12, +1.51] | -0.67 [-0.94, -0.39] | 0.579 |
| scGen (16b OOF 50%, s1) | 16-batch | L100 | +0.83 [+0.31, +1.58] | -0.11 [-0.19, -0.02] | 0.649 |
| Direct Ridge (sup.) | 16-batch | L100 | +1.34 [+0.69, +2.15] | +0.13 [+0.05, +0.23] | 0.689 |
| Stack P (50% mix, s1) | single-ref | L10 | +1.26 [+0.21, +2.64] | -0.41 [-0.64, -0.23] | 0.751 |
| Stack F (50% mix, s1) | single-ref | L10 | +1.15 [+0.26, +2.26] | -0.16 [-0.48, +0.16] | 0.752 |
| *B*<sub>syn</sub> (50% mix) | single-ref | L10 | -24.28 [-27.60, -20.58] | -6.44 [-6.72, -6.11] | 0.746 |
| CellOT (1-ref 50%, s1) | single-ref | L10 | -0.12 [-0.23, +0.01] | -0.35 [-0.48, -0.23] | 0.690 |
| scGen (1-ref 50%, s1) | single-ref | L10 | -1.61 [-2.29, -1.10] | -1.23 [-2.19, -0.44] | 0.532 |
| CellOT (16b OOF raw, s1) | 16-batch | L10 | +1.46 [+0.38, +2.78] | -2.09 [-2.83, -1.52] | 0.710 |
| CellOT (16b OOF 50%, s1) | 16-batch | L10 | +1.59 [+0.88, +2.51] | -0.42 [-0.59, -0.28] | 0.789 |
| scGen (16b OOF raw, s1) | 16-batch | L10 | +1.13 [-0.02, +2.60] | -0.52 [-0.97, -0.04] | 0.726 |
| scGen (16b OOF 50%, s1) | 16-batch | L10 | +1.36 [+0.57, +2.48] | -0.01 [-0.15, +0.15] | 0.781 |
| Direct Ridge (sup.) | 16-batch | L10 | +2.75 [+1.70, +4.06] | +0.58 [-0.10, +1.45] | 0.806 |
| Stack P (50% mix, s1) | single-ref | L1 | +1.19 [-0.55, +3.39] | -0.80 [-1.29, -0.40] | 0.853 |
| Stack F (50% mix, s1) | single-ref | L1 | +1.34 [-0.35, +3.40] | -0.16 [-1.06, +0.68] | 0.853 |
| *B*<sub>syn</sub> (50% mix) | single-ref | L1 | -18.41 [-23.99, -12.88] | -7.26 [-7.89, -6.61] | 0.848 |
| CellOT (1-ref 50%, s1) | single-ref | L1 | -0.11 [-0.45, +0.25] | -0.45 [-0.79, -0.12] | 0.815 |
| scGen (1-ref 50%, s1) | single-ref | L1 | -1.59 [-2.56, -0.73] | -0.47 [-1.54, +0.65] | 0.700 |
| CellOT (16b OOF raw, s1) | 16-batch | L1 | +1.58 [-0.61, +3.78] | -4.16 [-5.55, -3.02] | 0.820 |
| CellOT (16b OOF 50%, s1) | 16-batch | L1 | +2.69 [+1.39, +4.19] | -0.93 [-1.37, -0.57] | 0.875 |
| scGen (16b OOF raw, s1) | 16-batch | L1 | +1.84 [+0.09, +3.97] | -0.13 [-0.90, +0.74] | 0.821 |
| scGen (16b OOF 50%, s1) | 16-batch | L1 | +2.13 [+0.98, +3.67] | +0.29 [-0.02, +0.67] | 0.870 |
| Direct Ridge (sup.) | 16-batch | L1 | +6.16 [+3.40, +9.23] | +2.75 [+0.62, +5.18] | 0.892 |

Notes: Top subtable uses 5,000 culture-batch bootstrap draws on uncalibrated native *L*<sub>100</sub> predictions (row 1: sole prespecified primary comparison of differential response *y*; row 2: stability across seeds; row 3: Stack P versus five-step Stack F; row 4: Stack P versus the auxiliary five-reference-donor mean *B*<sub>0</sub>; see Methods). Bottom subtable uses 50,000-draw fixed-prediction batch-bootstrap intervals across logarithmic scales; Mean *r*<sub>*R*</sub> denotes mean within-donor Pearson correlation between predicted and observed stimulation responses across the 89 donors. Under native *L*<sub>100</sub> across both random seeds (202601 and 202602), 50% reference-mixed 16-batch CellOT and scGen spanned *S*<sub>*y*</sub> = -0.179% to -0.108% (CellOT s1 -0.177%, s2 -0.179%; scGen s1 -0.108%, s2 -0.165%).

**Extended Data Table 4.** Dual-inference functional programs (*L*_100_), TCR-64 HLA-II concentration, and global-denominator exclusions.

| **MSigDB program (*n*)** | **Multigene rep. (%)** | **Multigene Stack P *S<sub>y</sub>* (%) [95% CI]** | **Stack P bg *P* (H4/H16)** | **Multigene Ridge *S<sub>y</sub>* (%) [95% CI]** | **Ridge bg *P* (H4/H16)** | **Agg. rep. (%)** | **Agg. Stack P / Ridge *S<sub>y</sub>* (%)** |
|---|---|---|---|---|---|---|---|
| TCR signaling (64) | 6.0 | -0.166 [-3.667, +2.985] | 0.641/1.000 | +0.012 [-0.215, +0.309] | 0.284/1.000 | NA | NA |
| IL-2/STAT5 (118) | 4.5 | +0.015 [-0.270, +0.273] | 0.641/1.000 | +0.381 [+0.233, +0.555] | 0.012/0.052 | 8.7 | +5.90 / -0.17 |
| IFN-*α* prog. (61) | 25.3 | +0.925 [-0.079, +1.962] | 0.028/0.084 | +1.462 [+0.637, +2.342] | 0.004/0.016 | 85.3 | +2.32 / +3.20 |
| E2F targets (147) | 5.0 | +0.258 [-0.036, +0.580] | 0.213/0.709 | +0.330 [+0.146, +0.558] | 0.030/0.165 | 37.4 | -2.34 / +3.07 |
| **Gene-exclusion / influence test (*L*<sub>100</sub>)** | **Genes kept** | **Δ*G<sub>m</sub>*−Δ*G<sub>y</sub>* (pp) [95% CI]** | **Note** |  |  |  |  |
| TCR-64 full set (frozen global slopes) | 64 | +10.549 [+1.423, +17.575] | Top 3: *HLA-DRA* (+6.920), *HLA-DPA1* (+1.893), *HLA-DPB1* (+1.566) |  |  |  |  |
| TCR minus 3 HLA-II genes (frozen global slopes) | 61 | +0.258 [-0.689, +1.064] | Joint exclusion of *HLA-DRA*, *HLA-DPA1*, *HLA-DPB1* |  |  |  |  |
| Full gene space (refit) | 7,087 | +0.766 [+0.306, +1.364] | 50,000-draw refit batch-boot CI |  |  |  |  |
| Excl. all 8 *HLA* genes (refit) | 7,079 | +0.696 [+0.240, +1.306] | 50,000-draw refit batch-boot CI |  |  |  |  |
| Excl. 382 program genes (refit) | 6,705 | +0.708 [+0.259, +1.311] | 50,000-draw refit batch-boot CI |  |  |  |  |
| Within-fold drop top-1% (*K*=71, refit) | 7,016 | +0.056 [-0.181, +0.318] | Train-fold ranking and slope refit; fixed-OOF 50,000-draw boot CI; intersection 51/91 union |  |  |  |  |

Notes: Functional-program repeatability uses 128 + 128 cells per condition across all 89 donors. Bg *P* denotes two-sided empirical probability relative to the control median across 1,000 size- and abundance-matched background gene sets (Holm-adjusted over 4 programs, H4, or 16 program-by-metric comparisons, H16). The within-fold top-1% (*K*=71) row is a screening diagnostic whose bootstrap interval conditions on fold-specific gene selections and slopes (Methods).

**Extended Data Table 5.** Cohort composition and donor attrition.

| **Cohort** | **Processing stage** | **Donors** | **Batches** | **Exch. groups** | **Undir. pairs** | **Genes** | **Notes** |
|---|---|---|---|---|---|---|---|
| Soskic et al. (2022) | Published Phase-1/2 cohort | 119 | NA | NA | NA | 23,360 | 655,349 trajectory-filtered cells reported in Soskic et al. 2022 |
| Soskic et al. (2022) | Public Phase-2 QC matrix | 106 | NA | NA | NA | 23,537 | 713,403 QCed cells (Trynka Lab Phase-2 release; 142 pools) |
| Soskic et al. (2022) | Naive CD4+ T cells, 16 h, three 256-cell subsets (>=204,800 UMIs) | 102 | 18 | 19 | 217 | 7,087 | 5 reference-batch + 97 evaluation donors |
| Soskic et al. (2022) | Naive CD4+ T cells, 16 h, four 256-cell subsets (>=204,800 UMIs) | 94 | 18 | 19 | 183 | 7,087 | 5 reference-batch + 89 evaluation donors (183 evaluation pairs) |
| Soskic et al. (2022) | Primary evaluation set (four disjoint 256-cell subsets) | 89 | 17 | 18 | 183 | 7,087 | 366 directed pairs; fixed reference donor *d*<sub>ref</sub> from held-out 5-donor reference batch |
| Soskic et al. (2022) | Depth-repeatability subset (128 vs 256 cells per half) | 60 | 16 | 17 | n/a (paired subset) | 7,087 | Paired 128 vs 256 cells per half within the same 60 donors |
| Soskic et al. (2022) | MSigDB four-program and background gene partition | 89 | 17 | 18 | 183 | 7,087 | 382 program genes, 6,705 background genes, 8 HLA genes |
| HIRISA (GSE306664) | CD4+ T cells. PC query, IFN-*α* response within PD | 4 | 1 | 1 | 6 | 6,899 | One additional PC donor supplied both reference conditions. EXP-00756, 1,200 cells per group |

## References

1. Bunne, C. et al. How to build the virtual cell with artificial intelligence: priorities and opportunities. Cell 187, 7045–7063 (2024).

2. Roohani, Y. H. et al. Virtual Cell Challenge: toward a Turing test for the virtual cell. Cell 188, 3370–3374 (2025).

3. Ahlmann-Eltze, C., Huber, W. & Anders, S. Deep-learning-based gene perturbation effect prediction does not yet outperform simple linear baselines. Nat. Methods 22, 1657–1661 (2025).

4. Wu, Y. et al. PerturBench: benchmarking machine learning models for cellular perturbation analysis. Adv. Neural Inf. Process. Syst. 38 (Datasets and Benchmarks) (2025).

5. Kedzierska, K. Z., Crawford, L., Amini, A. P. & Lu, A. X. Zero-shot evaluation reveals limitations of single-cell foundation models. Genome Biol. 26, 101 (2025).

6. Viñas Torné, R. et al. Systema: a framework for evaluating genetic perturbation response prediction beyond systematic variation. Nat. Biotechnol. 44, 1050–1059 (2026).

7. Miller, H. E. et al. Deep learning perturbation models can outperform baselines on calibrated metrics. Nat. Biotechnol. 10.1038/s41587-026-03307-w (2026).

8. Huang, Y., Wang, H., Li, C. & Wilson, P. C. The recoverable resolution of cellular perturbation-response prediction. Preprint at bioRxiv 10.64898/2026.09.30.755756 (2026).

9. Vollenweider, M. & Bühlmann, P. Signal, bounds, and baselines: principles for evaluating virtual cell perturbation models. Preprint at bioRxiv 10.64898/2026.04.20.719650 (2026).

10. Molina, A. & Zhang, X. Perturbation response decomposition enables biologically aligned generalization to unseen perturbations and cellular contexts. Preprint at bioRxiv 10.64898/2026.07.24.740459 (2026).

11. Nicol, P. B., Shivakumar, S. & Irizarry, R. A. Spurious correlation inflates performance in single-cell perturbation prediction. Preprint at bioRxiv 10.64898/2026.05.07.723486 (2026).

12. Liang, W.-L. et al. A split-control criterion for few-shot adaptation in single-cell perturbation prediction. Preprint at bioRxiv 10.64898/2026.10.05.756906 (2026).

13. Ahlmann-Eltze, C. & Huber, W. Comparison of transformations for single-cell RNA-seq data. Nat. Methods 20, 665–672 (2023).

14. Soskic, B. et al. Immune disease risk variants regulate gene expression dynamics during CD4+ T cell activation. Nat. Genet. 54, 817–826 (2022).

15. Bunne, C. et al. Learning single-cell perturbation responses using neural optimal transport. Nat. Methods 20, 1759–1768 (2023).

16. Lee, C. & Ryu, J. Y. Toward immune virtual cells: an immune-aware benchmark of perturbation-prediction generalization. Brief. Bioinform. 27, bbag664 (2026).

17. Adduri, A. K. et al. Predicting cellular responses to perturbation across diverse contexts with State. Cell 189, 5914–5931.e20 (2026).

18. Cui, H. et al. scGPT: toward building a foundation model for single-cell multi-omics using generative AI. Nat. Methods 21, 1470–1480 (2024).

19. Dong, M. et al. Stack: in-context learning of single-cell biology. Preprint at bioRxiv 10.64898/2026.01.09.698608 (2026).

20. Lotfollahi, M., Wolf, F. A. & Theis, F. J. scGen predicts single-cell perturbation responses. Nat. Methods 16, 715–721 (2019).

21. Klein, D. et al. CellFlow enables generative single-cell phenotype modeling with flow matching. Preprint at bioRxiv 10.1101/2025.04.11.648220 (2025).

22. Brilli, D. & Georgila, M. Retrieval, not pretraining: Zo-1 sets the state of the art in single-cell perturbation prediction. Preprint at arXiv https://arxiv.org/abs/2612.04139 (2026).

23. Hoogland, J. et al. Evaluating individualized treatment effect predictions: a model-based perspective on discrimination and calibration assessment. Stat. Med. 43, 4481–4498 (2024).

24. Walther, A. et al. Reliability of dissimilarity measures for multi-voxel pattern analysis. NeuroImage 137, 188–200 (2016).

25. Diebold, F. X. & Lopez, J. A. Forecast evaluation and combination. Handbook of Statistics 14, 241–268 (North-Holland, 1996).

26. Harvey, D. I., Leybourne, S. J. & Newbold, P. Tests for forecast encompassing. J. Bus. Econ. Stat. 16, 254–259 (1998).

27. Jiang, P. et al. Systematic investigation of cytokine signaling activity at the tissue and single-cell levels. Nat. Methods 18, 1181–1191 (2021).

28. Oesinghaus, L. et al. A single-cell cytokine dictionary of human peripheral blood. Preprint at bioRxiv 10.64898/2025.12.12.693897 (2025).

29. Kang, H. M. et al. Multiplexed droplet single-cell RNA-sequencing using natural genetic variation. Nat. Biotechnol. 36, 89–94 (2018).

30. Jitschin, R. et al. Inflammation-induced glycolytic switch controls suppressivity of mesenchymal stem cells via STAT1 glycosylation. Leukemia 33, 1783–1796 (2019).

31. Huang, Y. et al. Single cell transcriptomic analysis of human mesenchymal stem cells reveals limited heterogeneity. Cell Death Dis. 10, 368 (2019).

32. Parsons, A. M., Ahsan, N. & Darling, E. M. Identifying immunomodulatory subpopulations of adipose stromal vascular fraction and stem/stromal cells through single-cell transcriptomics and bulk proteomics. Stem Cell Rev. Rep. 21, 1484–1500 (2025).

33. Zhang, C. et al. Eradication of specific donor-dependent variations of mesenchymal stem cells in immunomodulation to enhance therapeutic values. Cell Death Dis. 12, 357 (2021).

34. Larsen, M. et al. Single-cell RNA sequencing of human salivary gland derived mesenchymal stromal cells under cytokine treatment conditions. Dryad 10.5061/dryad.9ghx3ffv4 (2025).

35. Jin, P. et al. Interferon-gamma and tumor necrosis factor-alpha polarize bone marrow stromal cells uniformly to a Th1 phenotype. Sci. Rep. 6, 26345 (2016).

36. Rubinstein-Achiasaf, L. et al. Persistent inflammatory stimulation drives the conversion of MSCs to inflammatory CAFs that promote pro-metastatic characteristics in breast cancer cells. Cancers 13, 1472 (2021).

37. Bernett, J. et al. Guiding questions to avoid data leakage in biological machine learning applications. Nat. Methods 21, 1444–1453 (2024).

38. Youngblut, N. D. et al. scBaseCount: an AI agent-curated, standardized, auto-updated single-cell data repository. Cell 189, 5932–5944.e6 (2026).

39. Subramanian, A. et al. Gene set enrichment analysis: a knowledge-based approach for interpreting genome-wide expression profiles. Proc. Natl. Acad. Sci. U.S.A. 102, 15545–15550 (2005).

40. Liberzon, A. et al. The Molecular Signatures Database (MSigDB) hallmark gene set collection. Cell Syst. 1, 417–425 (2015).

41. Moss, N. et al. Dissecting type I and II interferon impacts on human immune cells in disease by a cell type-specific interferon response atlas. Preprint at bioRxiv 10.64898/2025.12.02.691676 (2025).

42. Conci, R. et al. Single-cell perturbation prediction near experimental reproducibility with GENESIS. Preprint at bioRxiv 10.64898/2026.10.30.763081 (2026).

43. Spearman, C. Correlation calculated from faulty data. Br. J. Psychol. 3, 271–295 (1910).

44. Brown, W. Some experimental results in the correlation of mental abilities. Br. J. Psychol. 3, 296–322 (1910).

