## Supplementary Information for "Donor-pair contrasts reveal missing individual signal in predicted T-cell responses"

*Correspondence: Meirong Qin (szqinmeirong@sina.com); Ping Wang (wangping662@sina.com).

### Extended Data Figures

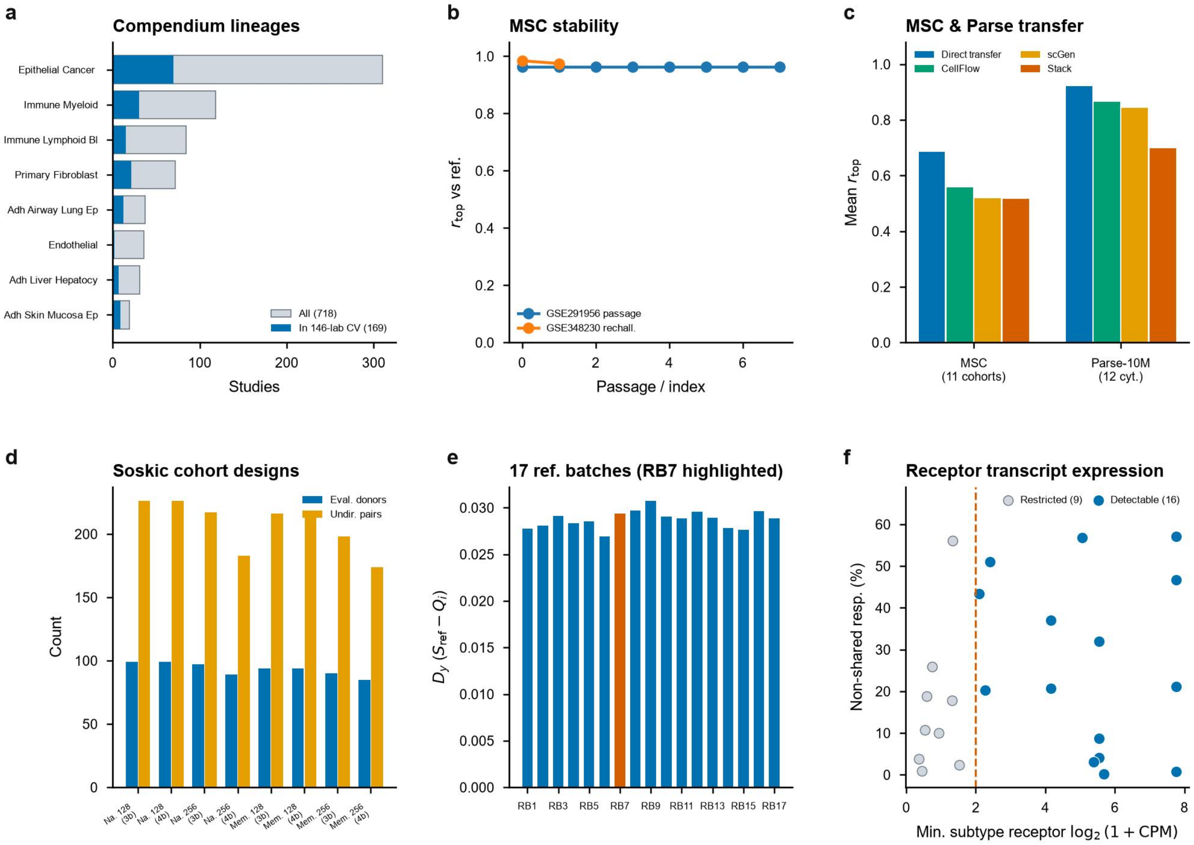


Extended Data Fig. 1 | Compendium composition, MSC stability, transfer baselines, and Soskic cohort design. a, Study counts across major lineage categories in the 718-study CytoSig v3 compendium (gray bars) and the 169 studies grouped into 146 laboratories used in strict five-fold resting cross-validation (blue bars; counts sum to 169). b, Serial passage (GSE291956, P0 to P7) and rechallenge (GSE348230) top-200 Pearson correlation ($r_{\text{top}}$) relative to reference profiles in primary MSCs. c, Mean $r_{\text{top}}$ for direct transfer, CellFlow, scGen, and Stack across 11 primary MSC cohorts and 12 Parse-10M cytokine tasks. d, Soskic cohort attrition showing eligible exchangeable donors and undirected pairs across naive and memory CD4+ T subtypes, subset sizes (128 versus 256 cells), and three-bag (3b) versus four-bag (4b) configurations. e, Baseline-subtraction matching alignment ($D_y$ for $S_{\text{ref}} - Q_i$) across all 17 held-out Soskic reference batches (RB1 to RB17; anonymous primary reference batch RB7 highlighted in vermilion). f, Minimum resting subtype receptor abundance ($\log_2(1+\text{CPM})$) versus Block-A non-shared response share across 25 receptor-annotated cytokines (16 detectable above threshold versus 9 restricted).

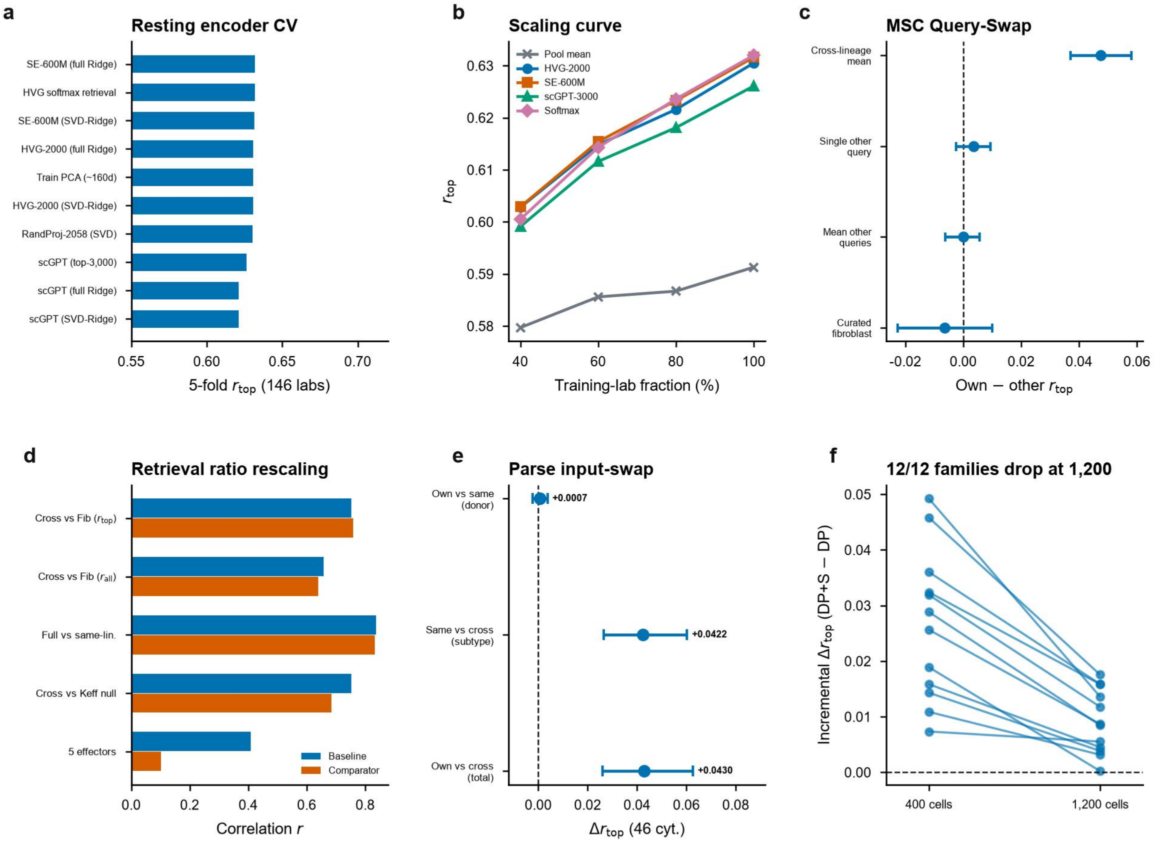


Extended Data Fig. 2 | Resting-RNA encoder convergence, MSC and Parse input swaps, and paired family scaling. a, Strict five-fold cross-validation ($r_{top}$, $N=146$ laboratory groups, 9,715 genes) across resting encoders and retrieval baselines. b, Training-laboratory fraction scaling curve (40% to 100%) comparing pool mean, 2,000-HVG ridge, State embedding (SE-600M), scGPT-3000, and softmax retrieval. c, Eleven-cohort MSC retrieval query-swap deltas ($r_{top}$ with 95% CIs) comparing own resting query against cross-lineage equal pooling, a single other MSC query, mean of other MSC queries, and curated fibroblasts. d, Cross-lineage retrieval equivalence and five-effector stoichiometry (*HLA-DRA*, *CIITA*, *CD274*, *IRF1*, *STAT1*) before and after Zo-1 baseline ratio rescaling. e, Parse-10M controlled input-swap decomposition of $r_{top}$ (mean and 95% CI) across 46 cytokines evaluated against a disjoint set of 1,600 PBS control cells. f, Paired 400- versus 1,200-cell weighted-NNLS LOCFO incremental $\Delta r_{top}$ (DPS minus DP, where DP combines direct transfer D and cross-subtype pooled prediction P via weighted NNLS and DPS adds Stack prediction S) across 12 representative cytokines (one per cytokine family, distinct from the 46-cytokine analysis in e; 12/12 families decrease at 1,200 cells). Both Block-B reference and Block-C query budgets scale from 400 to 1,200 cells (joint scaling; Online Methods).

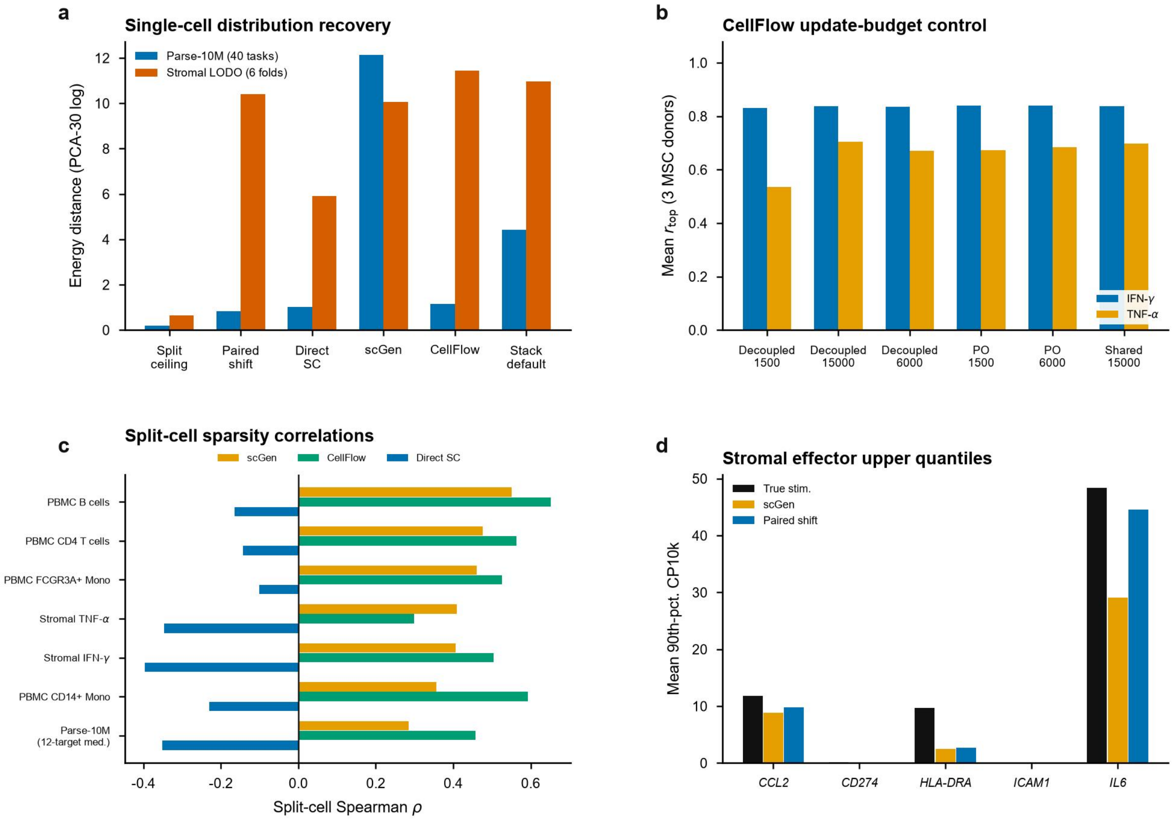


Extended Data Fig. 3 | Single-cell generative distribution fidelity, update-budget controls, and effector quantiles. a, PCA-30 log-space energy distance across Parse-10M (40 tasks, blue) and Dryad salivary-gland stromal LODO folds (6 folds, vermilion) comparing split-truth ceiling, paired shift, direct single-cell transfer, scGen, CellFlow, and Stack default sampling. b, CellFlow update-budget control across three salivary-gland MSC donors scaling decoupled and shared schedules from 1,500 to 6,000 and 15,000 iterations on IFN-gamma (blue) and TNF-alpha (amber). c, Donor-stratified split-cell Spearman correlations between stimulated detection fraction and log fold-change retention across stromal, GSE96583 PBMC, and Parse-10M tasks for scGen, CellFlow, and direct single-cell transfer. d, Mean 90th-percentile CP10k expression across true stimulated cells, scGen prompt-only, and paired-shift single-cell baseline for five stromal effectors (*CCL2*, *CD274*, *HLA-DRA*, *ICAM1*, *IL6*).

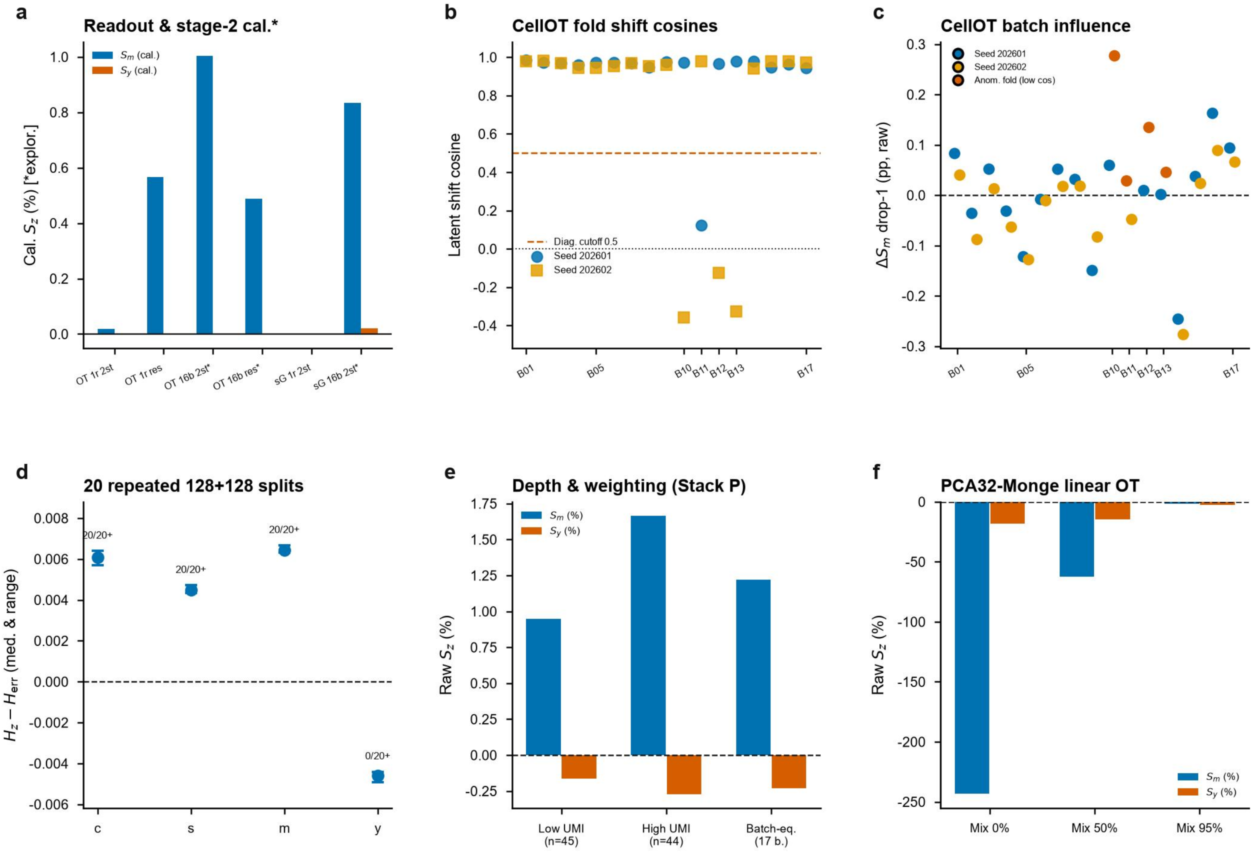



Extended Data Fig. 4 | Multi-donor readout modes, CellOT diagnostics, split-cell repeatability, depth stratification, and linear optimal transport. a, Exploratory stage-2 calibrated $S_m$ and $S_y$ (%) across single-reference and 16-batch training budgets and two-state versus residual-on-query readouts for CellOT and scGen (asterisks mark second-stage calibrated multi-donor models; the exploratory multi-donor comparison uses uncalibrated first-stage out-of-fold predictions; Online Methods). b, CellOT 16-batch latent shift cosines across all 17 folds and two seeds (202601 blue circles, 202602 amber squares; dashed line marks diagnostic cutoff 0.5). c, Single-batch leave-one-out influence on CellOT raw $S_m$ (pp) with low-cosine folds highlighted in vermilion. d, Cross-half error difference ($H_z - H_{\mathrm{err}}$; median and min-max range across 20 repeated 128-cell split halves of all 89 donors) across $c,s,m$, and $y$ for Stack P (50% mix). e, Sensitivity of Stack P (50% mix) raw $S_m$ and $S_y$ to query UMI depth stratification ($n=45$ low, $n=44$ high) and batch-equal weighting (17 batches). f, Closed-form 32-D PCA-Monge linear Gaussian optimal transport baseline (fitted on anonymous reference $d_{\mathrm{ref}}$; distinct from neural ICNN CellOT) across 0%, 50%, and 95% reference mixing.

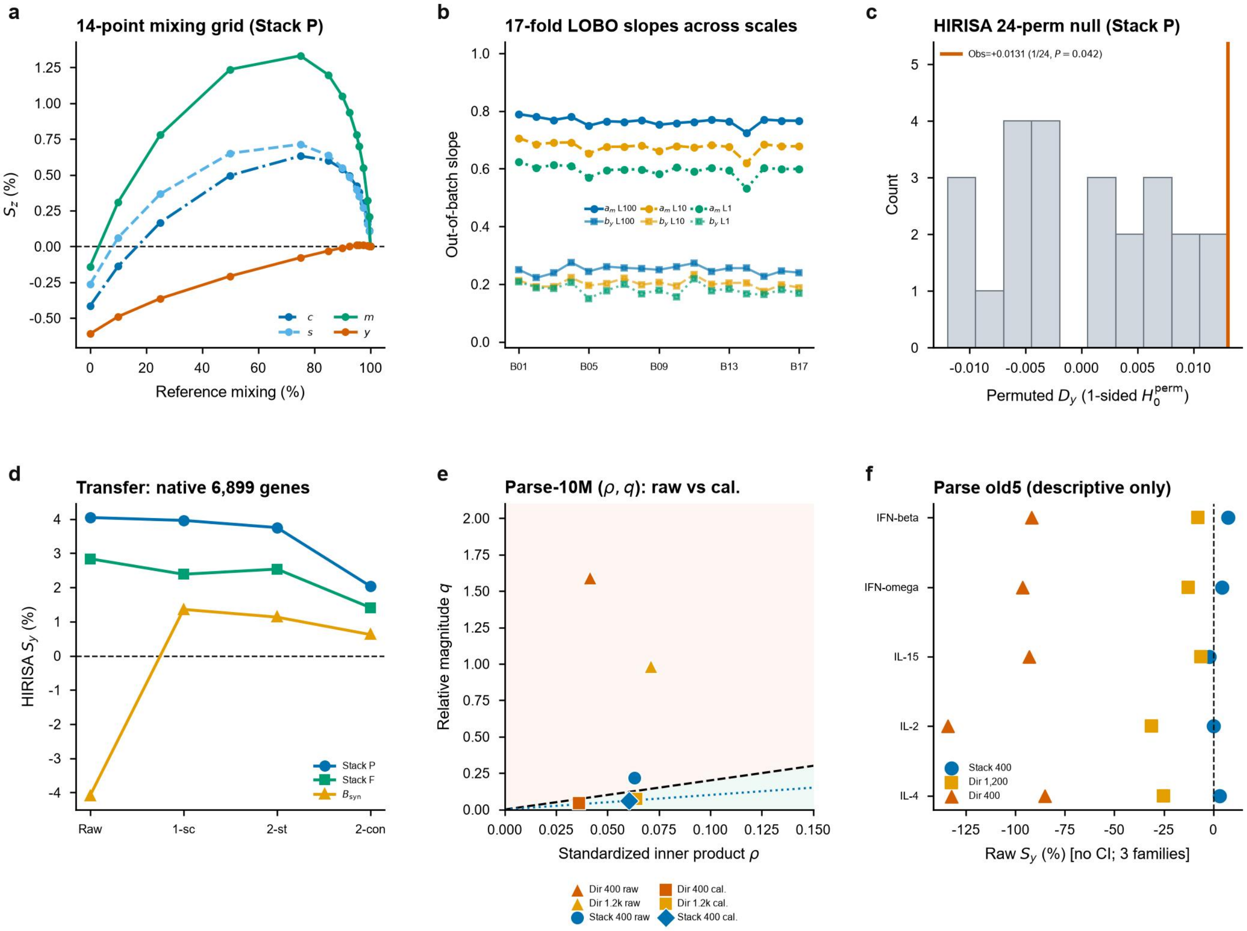


Extended Data Fig. 5 | Full reference-mixing grid, multi-scale LOBO calibration slopes, HIRISA transfer, Parse ($\rho$,$q$), and five-prior-cytokine summary. a, Full 0% to 100% 14-point pre-log linear-CP10k reference-mixing trajectories for Stack P (replicate 1) across $c$,$s$,$m$, and $y$ under native $L_{100}$. b, Fold-specific out-of-batch calibration slopes ($a_m$ and $b_y$) across all 17 leave-one-batch-out folds (B01 to B17) under $L_{100}$ (blue), $L_{10}$ (amber), and $L_1$ (green; native scale). c, Exact one-sided 24-permutation null histogram of $D_y$ on HIRISA GSE306664 ($n$=4 broad CD4+ T-cell donors, single batch EXP-00756) for Stack P (50% mix; observed +0.0131, rank 1/24, $P$=0.042 against $H_0^{\mathrm{perm}}$). d, Frozen Soskic-to-HIRISA calibration transfer on native 6,899 genes for Stack P, Stack F, and $B_{\mathrm{syn}}$ (50% mix). e, Parse-10M between-subtype standardized inner product and relative magnitude ($\rho$,$q$) coordinates before and after inside-bootstrap LOCFO calibration across 46 cytokines. f, Descriptive per-cytokine raw $S_y$ (%) for the five prior Parse-10M cytokines (three families only; CIs omitted due to 543/5,000 single-family degenerate resamples).

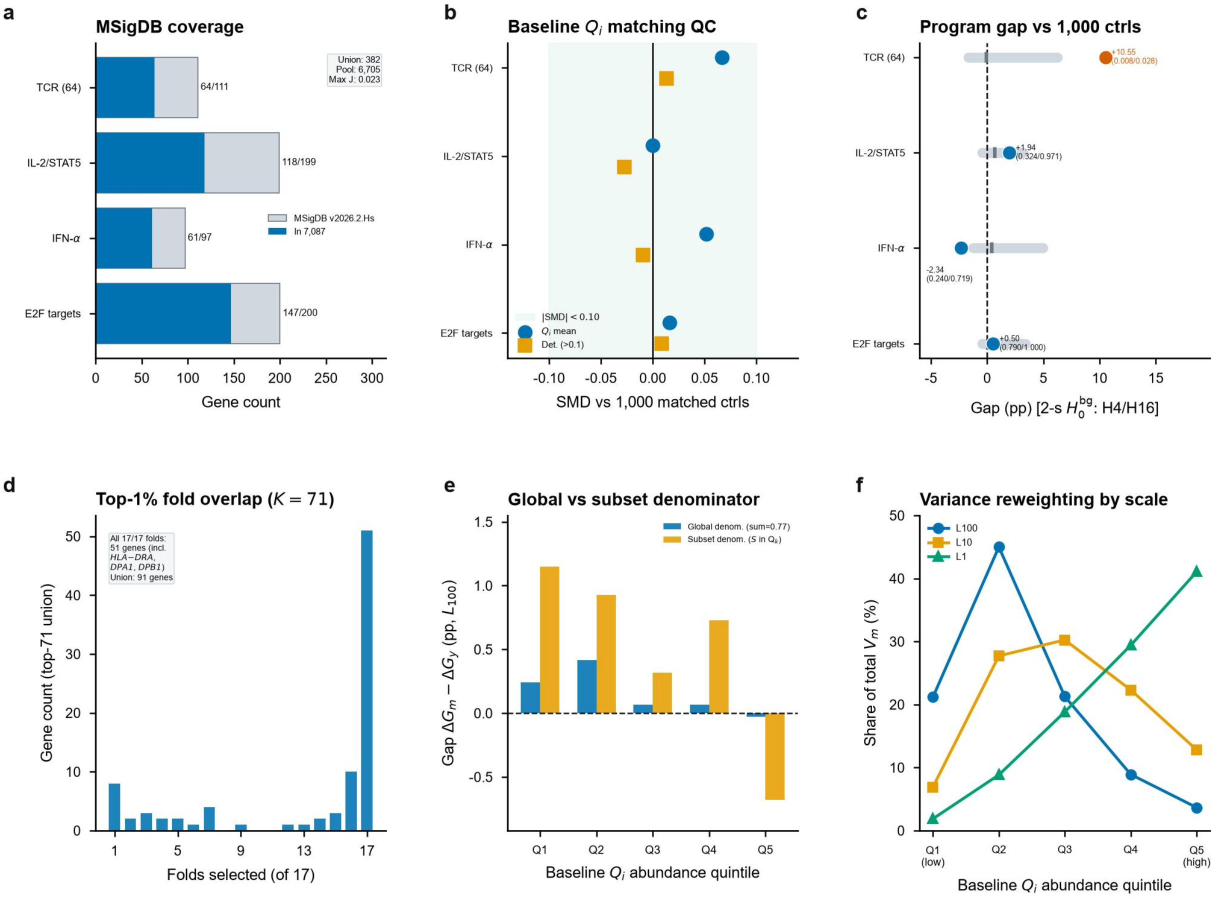


Extended Data Fig. 6 | MSigDB Human v2026.2.Hs diagnostics, top-1% fold overlap, and baseline-abundance variance reweighting. a, Gene-set coverage within the 7,087 evaluated Soskic genes (blue) relative to full MSigDB v2026.2.Hs sizes (gray), union size (382 genes), non-program background pool (6,705 genes), and maximum pairwise Jaccard overlap (0.023). b, Unstimulated input $Q_i$ baseline matching SMDs (mean $L_{100}(Q_i)$ and detection rate above 0.1 CP10k) versus 1,000 matched control gene sets per program (green band marks $|\mathrm{SMD}|<0.10$). c, Frozen-global-slope $\Delta G_m - \Delta G_y$ across the four programs versus 1,000 $Q_i$-matched controls ($H_0^{\mathrm{bg}}$; two-sided empirical Holm-4 / Holm-16 $P$ values shown; vermilion marks Holm-16 $P<0.05$). d, Recurrence histogram of genes appearing in the training-fold top-1% ($K=71$) exclusion list across 17 LOBO folds (51 genes selected in all 17/17 folds, including *HLA-DRA*, *HLA-DPA1*, and *HLA-DPB1*; union 91 genes; bootstrap intervals hold fold-specific selections and fitted slopes fixed). e, Comparison of global-denominator additive contributions (summing to full-space +0.766 pp) versus within-quintile subset-denominator gaps across $Q_1$ to $Q_5$ ($L_{100}$, frozen global slopes). f, Share of total condition-averaged variance $V_m$ carried by baseline $Q_i$ abundance quintiles under $L_{100}$, $L_{10}$, and $L_1$.

#### Supplementary Note 1 | Mathematical identities and group-centering equivalence

Let $C_{t,i}$ and $S_{t,i,k}$ denote linear-CP10k-aggregated, log-transformed expression vectors ($L_c(x)=\log_2(1+cx)$, primary $c=100$) for cell type $t$, donor $i$, and stimulus $k$, with $R_{t,i,k}=S_{t,i,k}-C_{t,i}$. Decomposing $R_i=S_i-C_i=\mu_R+\delta_i$ shows that subtracting unstimulated expression removes baseline state $C_i$ but retains the population-shared response $\mu_R$. Pairwise donor differences $y=R_i-R_j=\delta_i-\delta_j$ cancel $\mu_R$ identically. For cross-condition contrasts $c=C_i-C_j$ and $s=S_i-S_j$, the condition-averaged difference $m=(s+c)/2=c+y/2$ retains half of the response contrast and differs from pure baseline state, cellular memory, or shared stimulation response.

For any complete exchange group $g$ of size $n_g\geq 2$, the pairwise contrast mean square across all $n_g(n_g-1)$ ordered pairs equals the scaled within-group centered sum of squares:

$$\frac{1}{n_g(n_g-1)}\sum_{i\neq j}\|x_i-x_j\|^2=\frac{2}{n_g-1}\sum_{i\in g}\|x_i-\bar{x}_g\|^2$$

This equivalence guarantees identical $V_z$, $A_z$, $D_z$, $U_z$, and $S_z$ under pairwise and group-centered computation. All algebraic, group-centering, cross-contrast ($U_s+U_c=2U_m+U_y/2$), repeatability, scaled-transform, standardized difference ($\Delta S_z=100\Delta(\rho_z^2)-100\Delta[(q_z-\rho_z)^2]$), and two-condition ($S_y=100[2\mathbb{E}\langle\hat{y},s\rangle-2\mathbb{E}\langle\hat{y},c\rangle-A_y]/V_y$) identities follow directly from inner-product linearity and group-centering algebra.

Under orthonormal rotation $m'=(s+c)/\sqrt{2}$ and $y'=(s-c)/\sqrt{2}$, $U_s+U_c=U_{m'}+U_{y'}$, confirming that the coefficients 2 and 1/2 reflect scaling alone. On the $L_{100}$ joint variance scale $V_s+V_c=2.14419$, normalized weights are $w_m=2V_m/(V_s+V_c)=0.52278$ and $w_y=(V_y/2)/(V_s+V_c)=0.47722$. For paired responses $(R_i,R_j)$ and predictions $(\widehat{R}_i,\widehat{R}_j)$ with pair-midpoint prediction $\widehat{R}_{\mathrm{mid}}=(\widehat{R}_i+\widehat{R}_j)/2$, matched ($\mathrm{MSE}_{\mathrm{own}}$), swapped ($\mathrm{MSE}_{\mathrm{swap}}$), and midpoint ($\mathrm{MSE}_{\mathrm{mid}}$) mean squared errors satisfy $\mathrm{MSE}_{\mathrm{swap}}-\mathrm{MSE}_{\mathrm{own}}=D_y$ and $4(\mathrm{MSE}_{\mathrm{mid}}-\mathrm{MSE}_{\mathrm{own}})=2D_y-A_y=U_y$. Completing the square for the dataset-wide standardized inner product $\rho_z=D_z/\sqrt{A_zV_z}$ and relative magnitude $q_z=\sqrt{A_z/V_z}$ yields $S_z/100=\rho_z^2-(q_z-\rho_z)^2$; hence positive normalized skill requires $0<q_z<2\rho_z$ (with $\rho_z>0$). For predictors with zero contrast energy, standardized directional agreement is undefined and differential-response skill is zero whenever the observed contrast energy is positive. Post-log uniform scaling $t>0$ gives $U_z(t)=2tD_z-t^2A_z$ with optimum $t^*=D_z/A_z$ and zero-crossing $t_{\mathrm{crit}}=2D_z/A_z$. For culture-batch percentile bootstrap intervals, unadjusted two-sided 95% CIs take the 2.5% and 97.5% empirical percentiles, whereas four-target Bonferroni-adjusted 95% CIs across $(c,s,m,y)$ take the 0.625% and 99.375% empirical percentiles.

#### Supplementary Note 2 | Compendium resting encoders, MSC stability, and ratio rescaling

Strict five-fold laboratory-isolated cross-validation across 169 CytoSig v3 studies (69 RNA-seq and 100 MicroArray studies covering 62 and 87 laboratory groups, respectively, with 3 laboratory groups spanning both platforms for 146 unique laboratory groups; 9,715 genes) excluded all test-fold laboratory groups prior to feature selection, centering, scaling, and retrieval pooling (Extended Data Figs. 1a and 2a,b). Pool mean scored $r_{\mathrm{top}}=0.591$ and coarse lineage plus platform labels scored 0.605; continuous encoders converged tightly (official scGPT DataCollator 0.620, scGPT top-3,000 0.626, 2,058-d random projection 0.630, training PCA 0.631, 2,000-HVG ridge 0.631, State embedding (SE-600M) 0.632, and softmax retrieval 0.632 selecting $\tau=5.0$ in all five folds). The full CytoSig v3 compendium comprises 718 studies grouped into 573 laboratories and is distinct from the 11 primary MSC cohorts. Across those 11 MSC cohorts, acute IFN-gamma profiles remained conserved across passages P0 to P7 (0.964) and rechallenge (0.984 and 0.975; Extended Data Fig. 1b). Applying Zo-1 baseline ratio rescaling to already baseline-normalized cytokine log fold-changes amplified high-baseline repressed genes 2.9- to 7.9-fold relative to inducible effectors, reducing five-effector correlation (*HLA-DRA*, *CIITA*, *CD274*, *IRF1*, *STAT1*) from 0.409 to 0.102 across cross-lineage softmax retrieval (Extended Data Fig. 2d).

#### Supplementary Note 3 | Single-cell generative distribution recovery and update budgets

Single-cell distribution recovery and between-donor mean contrasts evaluate different targets (Extended Data Fig. 3). Across Parse-10M (40 tasks) and Dryad salivary-gland MSC leave-one-donor-out folds (6 folds), direct single-cell transfer achieved lower PCA-30 log-space energy distance (1.029 and 5.922; split-truth ceiling 0.190 and 0.640) than scGen prompt-only (12.128 and 10.055), CellFlow prompt-only (1.158 and 11.448), and Stack default sampling (4.414 and 10.971). Wasserstein-1 top-200 distances showed the same ranking for direct single-cell transfer (0.040 and 0.064) versus CellFlow (0.153 and 0.115) and scGen (0.241 and 0.115). Scaling CellFlow iterations from 1,500 to 15,000 restored minority-stromal TNF-alpha $r_{\mathrm{top}}$ from 0.535 to 0.704 (decoupled) and 0.699 (shared), matching prompt-only CellFlow at 1,500 to 6,000 iterations (0.673 to 0.684; Extended Data Fig. 3b). Donor-stratified split-cell controls showed positive Spearman correlations between stimulated detection fraction and amplitude retention for scGen and CellFlow, whereas direct single-cell transfer yielded negative correlations due to regression to the mean (Parse-10M 12-target median -0.351; Extended Data Fig. 3c). Effector upper quantiles exhibited pronounced attenuation under log-space generative smoothing (Extended Data Fig. 3d): in IFN-gamma stimulated MSCs, *HLA-DRA* 90th-percentile CP10k dropped from 19.42 (true) to 4.98 (scGen) and 5.32 (paired shift); in TNF-alpha stimulated MSCs, *IL6* dropped from 89.94 to 49.20 and 80.17.

#### Supplementary Note 4 | Neural-model training details, fold diagnostics, and normalization sensitivity

CellOT (bunnech/cellot commit 522d2b953da8ad244fcf36f64521487fdf763788) and scGen (scvi-tools 1.4.2, scgen 2.1.1) were trained on GPU across seeds 202601 and 202602. GPU training scripts and Online Methods use identical model architectures, random seeds, preprocessing, and optimization schedules. In 16-batch CellOT training, latent shift cosine exceeded 0.93 in 16/17 folds for seed 202601 (B11: 0.1243) and 14/17 folds for seed 202602 (B10: -0.3582; B12: -0.1248; B13: -0.3271). The exploratory comparison of multi-donor models included all 17 folds. We assessed the effect of excluding low-cosine folds separately. Under native $L_{100}$, 50% reference-mixed 16-batch CellOT and scGen spanned $S_y$ = -0.179% to -0.108% across both random seeds (CellOT seed 1: -0.177%, seed 2: -0.179%; scGen seed 1: -0.108%, seed 2: -0.165%). Row-sum inspection across the 7,087 evaluated Soskic genes confirmed that true profiles and Stack outputs had been normalized across 15,012 genes prior to slicing (median sums: 6,645.8 unstimulated, 7,856.2 stimulated, 6,667.2 Stack P 50%-mixed unstimulated, and 7,671.8 stimulated), whereas decoded CellOT and scGen outputs summed to 10,000 inside 7,087 genes. Unified common-7,087 renormalization on aggregated matrices prior to log transformation preserved the direction of Stack P's scale shift (+0.832 pp under $L_{100}$ to -0.123 pp under $L_1$, 95% CI -0.863 to +0.842 pp). Second-stage LOBO calibration of 16-batch neural OOF predictions introduces indirect fold dependencies and is treated as exploratory (Extended Data Fig. 4a).

#### Supplementary Note 5 | Functional programs, dual inference, and Parse-10M bootstrap check

Four human gene sets from GSEA-MSigDB Human v2026.2.Hs (retrieved 20 December 2026) were selected prior to program evaluation: REACTOME_TCR_SIGNALING (M15381; 64/111, 57.7%; composition set without directional aggregate score), HALLMARK_IL2_STAT5_SIGNALING (M5947; 118/199, 59.3%), HALLMARK_INTERFERON_ALPHA_RESPONSE (M5911; 61/97, 62.9%; transcriptional program only, no interferon stimulus applied), and HALLMARK_E2F_TARGETS (M5925; 147/200, 73.5%). Functional-program split-half repeatability used 128 + 128 cells per condition across all 89 donors (whereas the 256-cell depth comparison in Fig. 6a was restricted to the 60 donors with sufficient cells). Across the 382 unique covered genes (6,705 non-program background genes), baseline unstimulated input $Q_i$ matching achieved $|\mathrm{SMD}| \leq 0.067$ for mean $L_{100}(Q_i)$ and $\leq 0.028$ for detection rate ($Q_i > 0.1$ CP10k) relative to 1,000 matched control sets (Extended Data Fig. 6b). Dual inference separates 50,000-draw batch-bootstrap CIs testing $H_0^{\mathrm{zero}}$ from two-sided empirical $P$ values against 1,000 $Q_i$-matched background sets testing $H_0^{\mathrm{bg}}$, with both per-metric 4-program Holm and unified 16-test Holm adjustments. Re-evaluating the five prior Parse-10M cytokines (IFN-beta, IFN-omega, IL-15, IL-2, IL-4) revealed only three independent cytokine families, producing 543/5,000 degenerate family-bootstrap draws; CIs were omitted and estimates reported descriptively (Supplementary Table 1 and Extended Data Fig. 5f).

#### Supplementary Note 6 | Primary comparison, resampling and sensitivity analyses

Two resampling units are used across the study: culture batches for bootstrap confidence intervals (17 batches in Soskic) and donor labels within complete exchange groups for one-sided permutation tests of $D_y$ (50,000 draws across 18 exchange groups in Soskic; exact 24 permutations in HIRISA). The sole prespecified primary comparison of uncalibrated single-reference predictions (50% reference-mixed Stack P seed 1 versus $B_{\mathrm{syn}}$ on differential response $y$ under native $L_{100}$) used 5,000 culture-batch bootstrap draws ($\Delta U_y = +0.13514\ \log_2^2$, 95% CI +0.11715 to +0.15445; $\Delta S_y = +6.603$ pp, +6.241 to +6.978; full-response $M = +0.09507\ \log_2^2$, +0.06888 to +0.12353). This comparison appears in the first row of Extended Data Table 3. All four rows used the same 5,000 bootstrap draws. The second seed assessed stability. Comparisons with Stack F and the five-donor reference mean, and the condition-averaged contrast, were supplementary. The multi-donor analysis was exploratory and used first-stage out-of-fold predictions. Post hoc sensitivity analyses covering expression transforms ($L_{100}$, $L_{10}$, and $L_1$), standardized direction-versus-mismatch decomposition, baseline abundance quintiles, TCR-64 HLA-II and full-space gene exclusions, joint reporting of the two null hypotheses for the four previously selected gene sets, and condition-specific alignment used 50,000 culture-batch bootstrap draws with matched SHA-256-seeded batch weights (2.5% and 97.5% percentiles; four-target Bonferroni-adjusted 95% CIs use 0.625% and 99.375%). Second-stage calibration of 16-batch neural out-of-fold predictions carries indirect fold dependencies and is treated as exploratory. The within-fold top-1% ($K=71$; sensitivity $K=70$) analysis in Supplementary Table 3 is a screening diagnostic whose 50,000-draw bootstrap interval conditions on the fold-specific gene selections and fitted slopes estimated from the 16 training batches.

#### Supplementary Table 1 | Parse-10M symmetric 12-family budget scaling, 46-cytokine between-subtype contrasts, and five prior cytokines

| Analysis / Method | Subset (cytokines / families) | Raw or Uncal. | Calibrated or Diff. | 95% CI / Note |
| --- | --- | --- | --- | --- |
| Weighted-NNLS LOCFO (400 ref.+query cells) | 12 rep. cytokines (1 / family, $r_{\text{top}}$) | DP 0.3874 | DPS minus DP +0.0264 | [+0.0193, +0.0335] (12/12+) |
| Weighted-NNLS LOCFO (1,200 ref.+query cells) | 12 rep. cytokines (1 / family, $r_{\text{top}}$) | DP 0.4519 | DPS minus DP +0.0091 | [+0.0059, +0.0122] (12/12+) |
| Joint budget change (1,200 minus 400) | 12 rep. cytokines (1 / family, $r_{\text{top}}$) | n/a | -0.0173 | [-0.0222, -0.0126] (12/12 drop) |
| Subtype contrast: Direct 400 | 46 cytokines / 12 families | Raw -240.69% | Cal. +0.124% | [-0.090%, +0.355%] (12/46+) |
| Subtype contrast: Direct 1,200 | 46 cytokines / 12 families | Raw -83.02% | Cal. +0.399% | [-0.050%, +1.100%] (14/46+) |
| Subtype contrast: Stack NB 400 | 46 cytokines / 12 families | Raw -2.05% | Cal. +0.366% | [+0.047%, +1.014%] (15/46+) |
| Five prior cytokines: Direct 400 | 5 cytokines / 3 families | Raw -98.35% | Cal. +10.37% | CI omitted (543/5,000 degenerate draws) |
| Five prior cytokines: Direct 1,200 | 5 cytokines / 3 families | Raw -16.71% | Cal. +18.48% | CI omitted (543/5,000 degenerate draws) |
| Five prior cytokines: Stack NB 400 | 5 cytokines / 3 families | Raw +2.92% | Cal. +5.21% | CI omitted (543/5,000 degenerate draws) |

Notes: In the 12-family scaling analysis (rows 1 to 3; one representative cytokine per family, distinct from the 46-cytokine analysis in rows 4 to 6), DP denotes the Block-A weighted-NNLS combination of matched-subtype direct transfer (D) and cross-subtype pooled prediction (P), and DPS adds matched-subtype Stack prediction (S). Both Block-B reference and Block-C query budgets scale from 400 to 1,200 cells (joint scaling; Online Methods).

#### Supplementary Table 2 | Baseline $Q_i$ abundance quintiles: global-denominator additive contributions versus subset-denominator gaps (Stack P s1 vs $B_{\text{syn}}$)

| Scale | Quintile | $V_m$ share (%) | Global $\Delta G_m$ (pp) | Global $\Delta G_y$ (pp) | Global gap (pp) [95% CI] | Subset-denom. gap (frozen slope, pp) |
| --- | --- | --- | --- | --- | --- | --- |
| L100 | Q1 (lowest) | 21.17 | +0.250 | +0.006 | +0.244 [+0.090, +0.436] | +1.151 |
| L100 | Q2 | 45.00 | +0.429 | +0.012 | +0.416 [+0.206, +0.694] | +0.925 |
| L100 | Q3 | 21.27 | +0.061 | -0.006 | +0.067 [+0.002, +0.156] | +0.315 |
| L100 | Q4 | 8.91 | +0.064 | -0.001 | +0.065 [-0.000, +0.124] | +0.727 |
| L100 | Q5 (highest) | 3.65 | -0.030 | -0.004 | -0.025 [-0.058, +0.011] | -0.678 |
| L10 | Q1 (lowest) | 6.91 | +0.074 | +0.005 | +0.069 [+0.013, +0.138] | +0.999 |
| L10 | Q2 | 27.71 | +0.355 | +0.010 | +0.345 [+0.124, +0.637] | +1.246 |
| L10 | Q3 | 30.25 | +0.168 | +0.000 | +0.168 [+0.014, +0.380] | +0.555 |
| L10 | Q4 | 22.32 | +0.116 | -0.004 | +0.121 [-0.030, +0.282] | +0.541 |
| L10 | Q5 (highest) | 12.81 | -0.184 | -0.010 | -0.174 [-0.294, -0.046] | -1.346 |
| L1 | Q1 (lowest) | 1.87 | +0.004 | +0.005 | -0.001 [-0.022, +0.021] | -0.034 |
| L1 | Q2 | 8.84 | +0.140 | +0.012 | +0.128 [+0.048, +0.233] | +1.464 |
| L1 | Q3 | 18.83 | +0.237 | +0.008 | +0.230 [+0.084, +0.437] | +1.223 |
| L1 | Q4 | 29.40 | +0.270 | -0.010 | +0.280 [+0.029, +0.587] | +0.952 |
| L1 | Q5 (highest) | 41.07 | -1.100 | -0.038 | -1.062 [-1.546, -0.550] | -2.578 |

#### Supplementary Table 3 | Within-fold top-1% influence diagnostic ($L_{100}$)

| Genes dropped per fold | Full gap (pp) | Remaining $\Delta G_m$ (pp) | Remaining $\Delta G_y$ (pp) | Remaining gap (pp) [fixed-OOF 95% CI] | Intersection / union (17 folds) | *HLA-DRA/DPA1/DPB1* folds dropped |
| --- | --- | --- | --- | --- | --- | --- |
| $K=71$ (round(1%)) | +0.766 | +0.055 | -0.001 | +0.056 [-0.181, +0.318] | 51 / 91 (median J = 0.868) | 17 / 17 / 17 |
| $K=70$ (floor(1%)) | +0.766 | +0.056 | -0.001 | +0.057 [-0.183, +0.322] | 50 / 90 (median J = 0.892) | 17 / 17 / 17 |

Notes: For each held-out batch, genes were ranked and calibration slopes were refitted using the other 16 batches. Bootstrap intervals (50,000 draws) were obtained by resampling held-out batch contributions while holding fold-specific gene selections and fitted slopes fixed; gene selections were not recomputed inside bootstrap draws.
